# Flexible antibody structure revealed via X-ray scattering with electron density augmentation and electron paramagnetic resonance with spin carrier proteins

**DOI:** 10.64898/2026.12.10.773141

**Authors:** Karndeep Singh, Thomas Schmidt, Shayna Hilburg, Xiaobing Zuo, Christina Bergonzo, Veronika Szalai, Alexander Grishaev

## Abstract

The intrinsic flexibility of monoclonal antibodies (mAbs) plays a pivotal role in their biological function by influencing downstream interactions. However, this flexibility poses numerous challenges for experimental characterization by conventional structural biology techniques. Due to their large size and the limited number of experimental constraints available by a single experimental technique, an integrative approach that incorporates multiple techniques is necessary to characterize the conformational ensemble of large, flexible multi-domain proteins such as mAbs. Here, we present the first solution conformational ensemble of a full-length mAb, NISTmAb, by integrating multiple datasets of double electron-electron resonance (DEER) and small-angle X-ray scattering (SAXS) data and performing cross-validation throughout the model refinement. The resulting, fitted structural ensemble of NISTmAb revealed unique interactions between the Fab/Fc domains, a wide array of conformations sampled by the mAb’s domains, and the impact of the Fc domain on the conformational states of the Fab-Fab domains. Our approach highlights the complex biomolecular motions that large multi-domain proteins can adopt and the necessary experimental content that is required to investigate this intrinsic flexibility in solution.

## Introduction

Monoclonal antibodies (mAbs) are a rapidly growing class of modern therapeutics due to their specificity with cell-surface receptors and ligands, their broad clinical applicability for a multitude of diseases, and the ability to optimize their pharmacological properties. [1, 2] The structures, dynamics, and overall flexibility of mAbs regulate functions such as antigen recognition, immune responses, and intracellular communication. [3, 4] To continue to develop this class of biotherapeutics and improve their efficacy, the structures and dynamics must be experimentally characterized as they play a crucial role in dictating the functions. Despite the steady success of experimental and computational biophysics in the characterization of biomolecular structures over the last five decades, our understanding of molecular flexibility and conformational heterogeneity remains limited, particularly for systems sampling broad continuous distributions of conformations as seen with intrinsically disordered proteins or large multi-domain proteins (i.e. mAbs, >100 kDa in size) and oligonucleotides with flexible linkages. On one hand, these challenges reflect the scarcity of experimental techniques suitable for those purposes, as tools such as X-ray crystallography and single-particle cryo-electron microscopy (cryo-EM) operate under the assumption of underlying discrete sets of atomic coordinates. X-ray crystallography and cryo-EM depict static snapshots and struggle to capture the dynamics of the biomolecules due to the lack of experimental constraints needed to generate an accurate, conformational ensemble. [5, 6] On the other hand, the rapid expansion of the number of degrees of freedom generally outpaces the number of experimental restraints available from techniques such as nuclear magnetic resonance (NMR) spectroscopy, single-molecule fluorescence resonance energy transfer (FRET), or solution scattering. In characterization of biomolecular flexibility, the lack of experimental restraints is alleviated by application of advanced simulation techniques, recently complemented by the introduction of artificial intelligence (AI) based structure prediction (e.g. AlphaFold 3). [7] However, simulation-based analyses are affected by the imperfections of the molecular force fields and the limited accessible sampling timescales, while AI-based structure prediction tools are hindered by the near-absence of adequate characterization of biomolecular flexibility in their training datasets, leading to prediction errors for flexible proteins and oligonucleotides. [7–10] A recent study concluded that none of the existing methods of protein structure prediction can correctly recover the conformational distribution of a two-domain protein containing a flexible linker. [11] Integrative applications of multiple techniques have emerged as a powerful approach for increasing the density of experimental restraints for flexible systems. [12] Whether supported by ensembles of crystal structures [13], or molecular dynamics simulations [14], such approaches require guidance from cross-validation, both for minimization of model overfitting [15] and optimization of the combined application of disparate data streams. [16] In the Bayesian sense, both the prior distribution of structural models and the restraining capacity of the experimental data determine the accuracy or the predictive power of the derived model.

Solution scattering of X-ray or neutron radiation (SAXS/SANS) is one of the leading tools for studying flexible biomolecules, as scattering intensity is directly averaged over all conformations and timescales present during data measurement. Whether used in isolation or in combination with other methods, it provides structural insights for systems resisting characterization with the conventional techniques of structural biology such as X-ray crystal diffraction, cryo-EM, or NMR spectroscopy. The drawback of solution scattering is the limited information content in the recorded one-dimensional data compared to the large number of parameters defining multi-dimensional distributions of three-dimensional structures. This challenge has been traditionally addressed by introduction of contrast variation, where independent neutron or X-ray scattering datasets are obtained by adjusting the contrast of the solution relative to the studied biomolecule. [17, 18] Alternatively, molecular fragmentation can be used to increase data information content for multi-subunit systems. For example, on a three-part system (A-B-C), this strategy includes collection of the scattering data on the A-B and the B-C truncation variants in addition to the data recorded on the complete A-B-C system.

Double electron-electron resonance (DEER) electron paramagnetic resonance (EPR) spectroscopy is another powerful technique to support structure characterization as it has the capability to define distance distributions between sites carrying unpaired electron labels at the length scales from 2 nm to 8 nm on protonated targets [19–26] or up to 16 nm on perdeuterated proteins. [27–29] The information content of DEER data can be increased by varying the location of the electron spin pairs attached to the studied molecule, with each measured set constituting an independent distance restraint.

We have previously used combinations of SAXS and DEER data underpinned by molecular dynamics simulations to determine structures of the flexible fragment crystallizable (Fc) domain of the NISTmAb monoclonal antibody (RM 8671), a popular IgG1κ class standard reference material [30, 31] and a NISTmAb fragment containing its two antigen-binding (Fab) domains connected via a flexible linker (Fab_2_).[32] Despite over 6000 structures of individual Fab and Fc domains solved via X-ray crystallography and cryo-EM in the Protein Data Bank (PDB) [33], the native conformations of complete antibodies remain elusive with only 4 structures of full-length mAbs deposited in the PDB [34–37], and their Fab/Fab and Fab/Fc conformations are likely affected by crystal cell contacts. The lack of information on the overall structure of antibodies in solution hinders our understanding of immune system signaling and creates challenges in drug development and formulation optimization. We have previously designed sets of ^2^H– and electron spin-labeled affinity proteins (SLAPs) for protein A (pA) and protein L (pL) that bind to the Fc and the Fab domains, respectively, for long-distance inter-domain DEER measurements on non-isotopically labeled NISTmAb. [31, 32] The combined application of DEER and SAXS to investigate the Fc domain led to the definition of both the magnitude and the modes of motion between its CH3 and CH2 sub-domains, which are important for understanding cell signaling via Fc receptor binding. [31] Investigation of Fab_2_ via DEER and SAXS provided a detailed view of the asymmetrical ensemble of open and closed states sampled by this seemingly simple two-domain protein. Here, we use the previously developed pA and pL SLAPs in tandem to determine the structure of the entire NISTmAb antibody (≈150 kDa in size) as a three-domain protein exhibiting variable positioning of both the Fab and Fc domains.

To probe the distributions of the NISTmAb domains, we supplement spin pair pL/pL DEER data recorded on NISTmAb(pL)_2_ complexes with the spin quadruplet measurement on the NISTmAb(pL)_2_(pA)_2_ complex. The 4-spin DEER data are a function of the pA/pA separation reporting on the Fc domain, the pL/pL separation reporting on the Fab/Fab distribution, and the two pA/pL spin pairs reporting on the relative positioning of the Fab and the Fc domains. The combined fit of the DEER data recorded on the NISTmAb(pL)_2_ and the NISTmAb(pL)_2_(pA)_2_ complexes thus allows the definition of both the Fab/Fab and the Fab/Fc domain positioning.

To increase the information content of SAXS data, we introduce the strategy of electron density augmentation (EDA), distinct from both the contrast variation and the molecular fragmentation approaches, while achieving a similar expansion of the number of accessible datasets. Our approach involves the collection of SAXS data not only on the molecule of interest such as NISTmAb, but also on its complexes with known binding partners that sample the same unknown structural distribution of the target while producing distinctly different scattering intensity curves. Specifically, in addition to the SAXS data on NISTmAb, we record and fit simultaneously the scattering data on NISTmAb(pA)_2_, NISTmAb(pL)_2_, and NISTmAb(pL)_2_(pA)_2_ complexes. The joint fit of four scattering datasets is thus expected to increase the accuracy of the derived structural ensemble compared to the common use of a single scattering intensity curve. The combined use of multiple DEER and SAXS datasets is aimed at addressing the challenges of handling the diverse set of NISTmAb conformations expected from the flexibility of its inter-domain hinges.

## Results

We probe the Fab/Fab relative positioning by DEER, using NISTmAb(pL)_2_ complexes with nitroxide spin labels attached to the pL subunits via mutants A43C, T53C, A57C, and A68C. Similar to our previous analysis of the Fab_2_(pL)_2_ construct, we fit all DEER data simultaneously and in combination with the SAXS data, as the accessible 20 μs to 30 μs dipolar delays are insufficient for reliable extraction of long-ranged (> 10 nm) inter-spin distance distributions from the individual DEER datasets.[38] Comparisons of the NISTmAb(pL)_2_ DEER data collected for the T53C and the A57C variants of pL with the corresponding datasets previously recorded at the identical conditions on the Fab_2_(pL)_2_ construct (**Figure S1**) indicate that the relative Fab domain positioning in the isolated Fab_2_ is different from that in the complete NISTmAb, pointing to the Fc domain as the most likely cause.

The relative distribution of the Fab and the Fc domains is probed via DEER data on the NISTmAb(T53C-pL)_2_(A25C-pA)_2_ sample containing both the T53C-pL SLAPs complexed with the Fab domains and the A25C-pA spin carriers complexed with the Fc domain. The analysis of this four-spin dataset requires a specialized 5-dimensional fit, which includes differential weighting of the pA/pA, the pL/pL, and the pA/pL distributions in addition to the background function. These data become an informative restraint as up to two thirds of the measured signal originate from the pA/pL distribution, with the additional one sixth contributions from the pL/pL and the pA/pA distributions, assuming identical label incorporation in pA and pL.

In line with our previous study of a NISTmAb Fab_2_ fragment, we determine the conformations of the complete antibody by optimizing N-member structure ensembles against all recorded SAXS and DEER data, starting from models representing prior constraints on the intra– and inter-domain geometries. To gauge the effect of the prior structural information, we performed separate ensemble fits starting from NISTmAb structures generated via combined 38 μs of all-atom molecular dynamics (MD) simulations in explicit water (18000 protein conformations in total), as well as an approximate Monte Carlo (MC) sampling of the inter-domain positions (20000 conformations). The MC procedure is a coarse-grained extension of the MD sampling, as it employs the MD-extracted ranges of Fab-Fab and Fab-Fc linker lengths as distance restraints for efficient exploration of broad and well-separated inter-domain distributions. However, MC sampling does not properly model close inter-domain approaches, as the inter-domain interactions are reduced to hard-sphere repulsion. In contrast, MD produces a more realistic representation of close inter-domain contacts while under-weighting large inter-domain separations. The difference between the MC– and MD-based structure sets is apparent from their gyration radii. With the narrower and more compact distribution sampled by MD, 90% of these structures fall below the experimental R_gyr_ value (5.13±0.09) nm from the NISTmAb SAXS data (**Figure S2**). Compared to the more diffuse sampling of the MC procedure, MD results in tightly defined clusters of structures representing favorable inter-domain interactions accessible from the starting geometries on the simulation’s timescale. With only 2 % of structures in the MC and the MD starting ensembles within 0.2 nm of each other, MC and MD are exploring entirely different sets of conformations. Nonetheless, both ensembles contain Fab domains predominantly above the Fc, with the remaining ones positioned across the face of the Fc domain rather than at its side (**Figure S3**).

When inserting the pL and the pA coordinates into the MD-generated NISTmAb ensemble, we noticed that 26 % of these structures exhibit inter-domain clashes involving the SLAPs, with 87 % of those involving pA coordinate overlaps. This observation raises the question of whether domain positioning in NISTmAb is affected by the presence of auxiliary proteins. The 14 amino acid Fab/Fab linker is too short to allow cross-Fab/pL or pL/pL interactions, but the 18 amino acid linker between the Fab and the Fc domains is long enough for potential Fab/pA or pL/Fc contacts. To investigate that possibility, we have recorded DEER data on the NISTmAb(A57C-pL)_2_(wt-pA)_2_ sample containing two A57C pL bound to the Fab domains and two copies of wild-type (wt) pA bound to the Fc domain. Comparison of these pL/pL data to the DEER dataset recorded on the NISTmAb(A57C-pL)_2_ sample shows no differences outside the measurement uncertainty (**Figure S4**), indicating that Fab/Fab distribution in NISTmAb is unaffected by the presence of Fc-bound pA.

As an additional test, we separated our experimental data into two sets, one recorded on the samples containing pA – NISTmAb(pA)_2_ and NISTmAb(pL)_2_(pA)_2_ SAXS, pL/pA DEER, and NISTmAb(A57C-pL)_2_(wt-pA)_2_ DEER – and the other recorded without pA in the samples (NISTmAb and NISTmAb(pL)_2_ SAXS and all pL/pL DEER data, including NISTmAb(A57C-pL)_2_. We then performed separate ensemble fits on these two data subsets starting from the MC-generated inter-domain distribution. The two resulting ensembles show no significant differences in both Fab/Fab and Fab/Fc domain positioning (**Figures S5, S6, and S7**). In summary, we see no evidence that the presence of pA impacts the inter-domain distributions sampled by NISTmAb in solution. We have therefore removed the structures exhibiting clashes involving auxiliary proteins from the starting MD ensemble.

Average data fit and cross-validation χ^2^ values are 13 % and 23 % lower, respectively, when optimizations are started from the MC ensemble or the MD ensemble (**Table S1**), possibly related to over-compactness of the latter, as noted above. Nonetheless, the relative positions of the Fab and the Fc domains are similar in the best-best MC and MD ensembles (**Figure 1**), indicating that the information content of our combined SAXS and DEER dataset is sufficient to overcome the difference in these two starting structure sets. For simplicity, we will focus the subsequent discussion on the ensembles obtained via fits of the MC-generated initial structure set.

**Figure 1.**
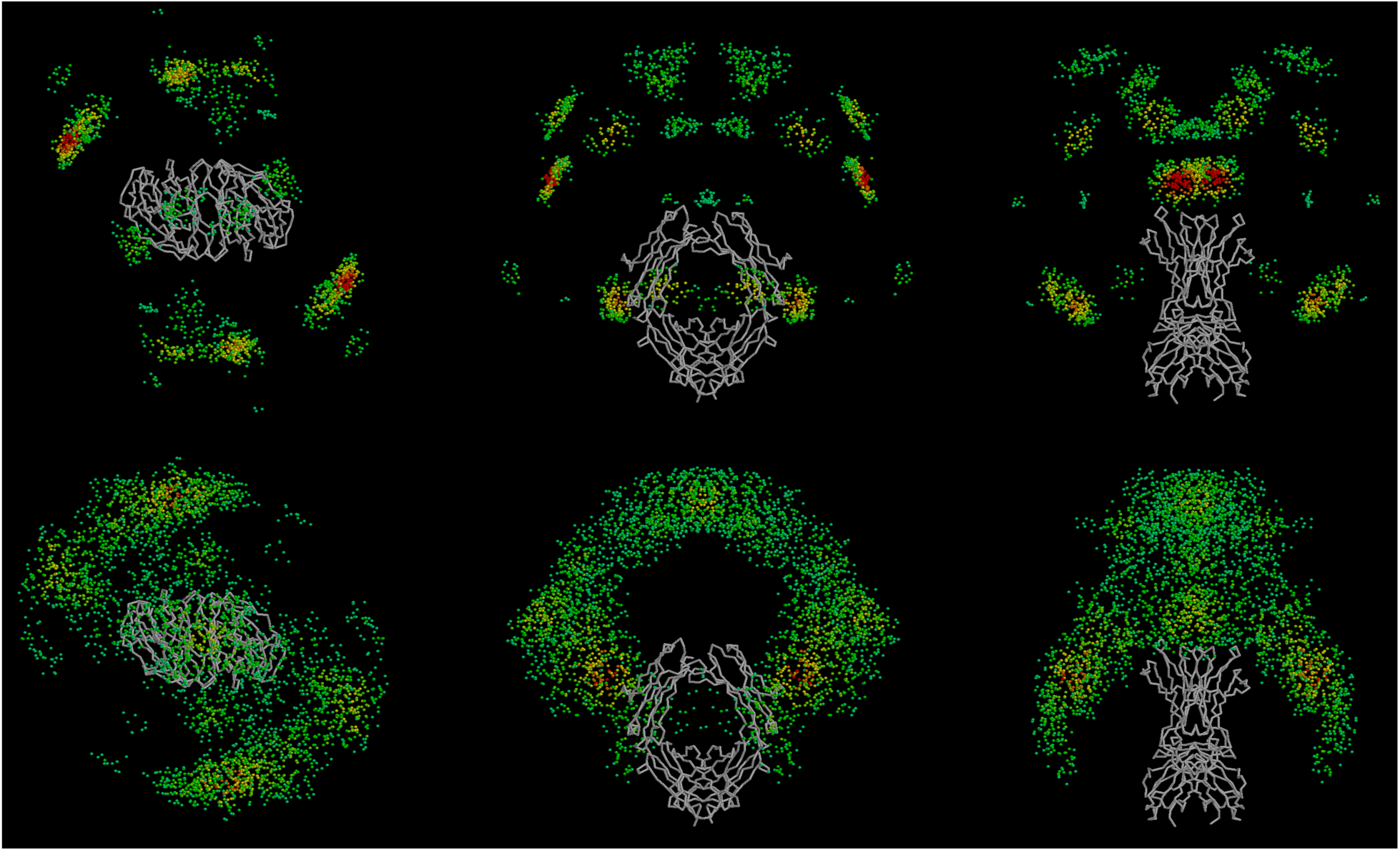
Distributions of the centers of mass of Fab domains (colored dots) with respect to the coordinate frame of the Fc domain (grey backbone) in NISTmAb. The top row shows the distribution optimized from the MD-generated structures, and the bottom row shows the distribution from the MC-generated models, both averaged over 200 reconstructions of 20-structure ensembles. Left, center, and right panels show views with respect to the top, front, and side of the Fc domain in grey, respectively. The coordinate axes are defined by the eigenvalues of the moments of inertia tensor for the CH3 sub-domain of the orienting Fc domain (**Figure S8**). Fab center-of-mass positions are symmetrized via a π rotation around the C_2_ axis of the Fc domain (vertical for the center and right panels and perpendicular to the plane of view for the left panel). Dot colors denote the local density of structures in the best-fit ensembles with the progression from blue to green to red corresponding to its increase.

To gauge the impact of the fitted ensemble size, we also performed optimizations ranging from N=2 to N=40, monitoring both the fit and the cross-validation statistics as indicators of data match and model accuracy (**Tables S2 and S3, Figure S9**). We observe steady improvements with the ensemble size up to the largest tested, indicating broad conformational variability. Extrapolating from the N = 2 ensembles with the worst fit and cross-validation statistics, single-structure treatment is expected to be an inadequate representation of the conformations sampled by the NISTmAb in solution. We chose N = 20 ensembles for the subsequent discussion as the balance between data fit and model parsimony. The optimized NISTmAb ensembles fit the SAXS and DEER experimental data within their respective experimental uncertainties (**Table S3, Figures 2 and 3**).

**Figure 2.**
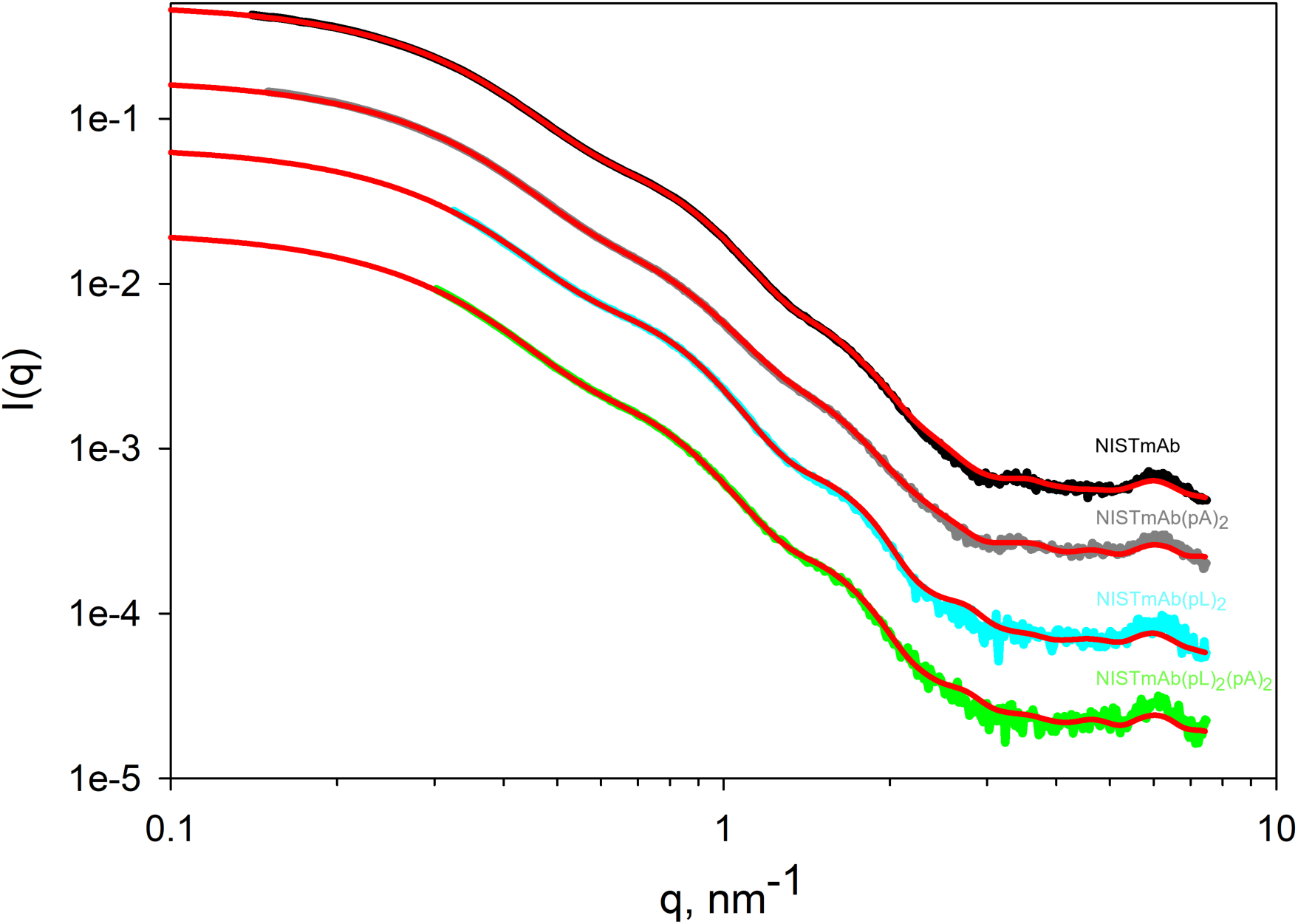
SAXS data fits by the optimized NISTmAb structure ensembles. Experimental X-ray scattering data for NISTmAb, NISTmAb(pA)_2_, NISTmAb(pL)_2_, and NISTmAb(pA)_2_(pL)_2_ are shown in black, grey, cyan, and green, respectively. Data predicted from the best-fit ensembles are shown in red. SAXS curves are offset for clarity. Individual ensembles include up to 20 NISTmAb models selected from 20000 MC-generated initial structures.

**Figure 3.**
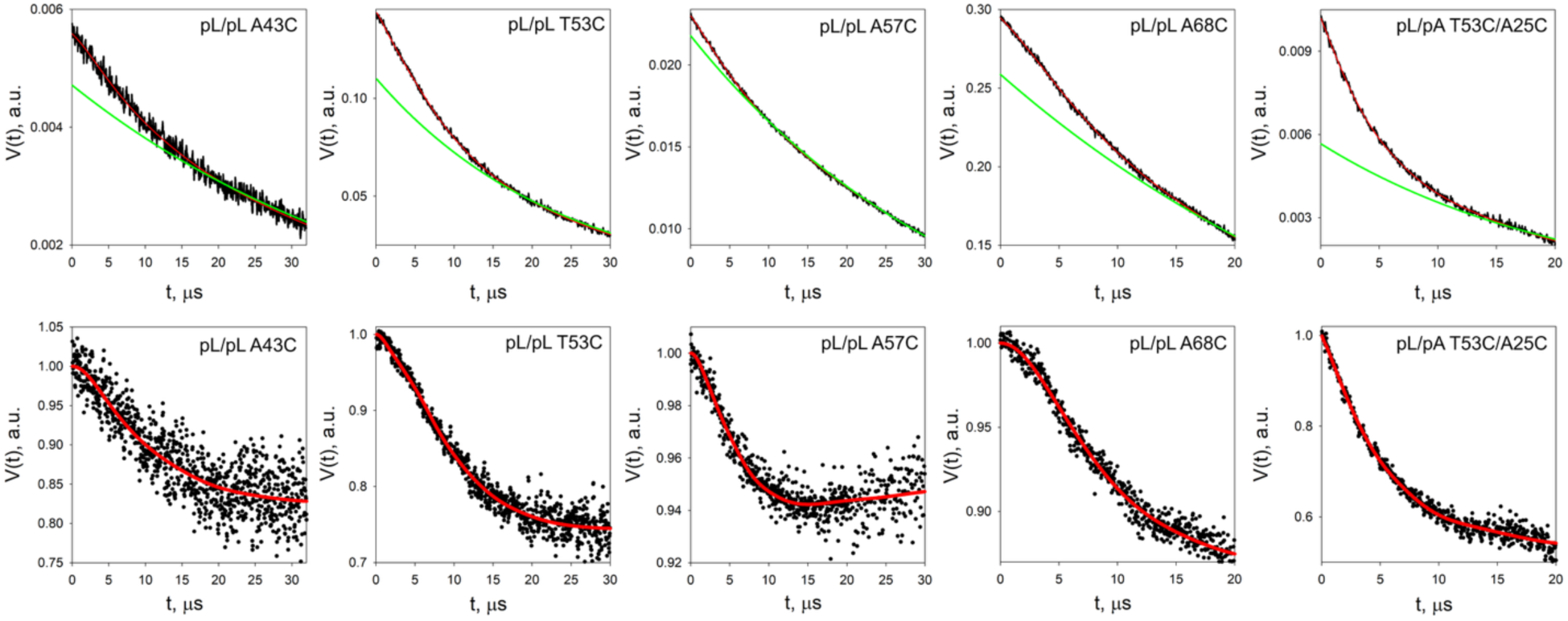
The fits of the experimental pL/pL and pL/pA DEER data by the optimized NISTmAb structure ensembles. The specific pA and pL mutants are listed in each panel. The experimental V(t) data are shown in black. The data predicted from the best-fit ensembles are shown in red for the total DEER signals and in green for the inter-molecular backgrounds. The top row displays the fits to the complete experimental datasets, and the bottom row shows the fits to the background-free intra-molecular signals. Fitted ensembles include up to 20 individual models of NISTmAb selected from the 20000 initial MC-generated structures.

The largest contributions to the ensembles’ definition come from the NISTmAb and the NISTmAb(pA)_2_ SAXS data, as well as the pL/pL DEER data for the A57C and the A68C labels, as indicated by the largest ratios between the cross-validated and fitted χ^2^ values (**Tables S2 and S3**). The distance distributions between the electron spins in the Fab-bound pL units correspond to averages and standard deviations of (13.1 ± 2.4) nm for A43C, (12.7 ± 2.4) nm for T53C, (10.4 ± 1.9) nm for A57C, and (12.8 ± 2.6) nm for A68C (**Figure 4**). Despite differences in distribution shapes, main peak positions for three of the four investigated pL/pL spin pairs are similar: 13.9 nm for T53C, 14.2 nm for A68C, and 14.6 nm for A43C. Consistent with the earlier observations for Fab_2_, the pL/pL SLAP distances for the A57C label are the shortest among those measured, with the main peak at 10.9 nm.

**Figure 4.**
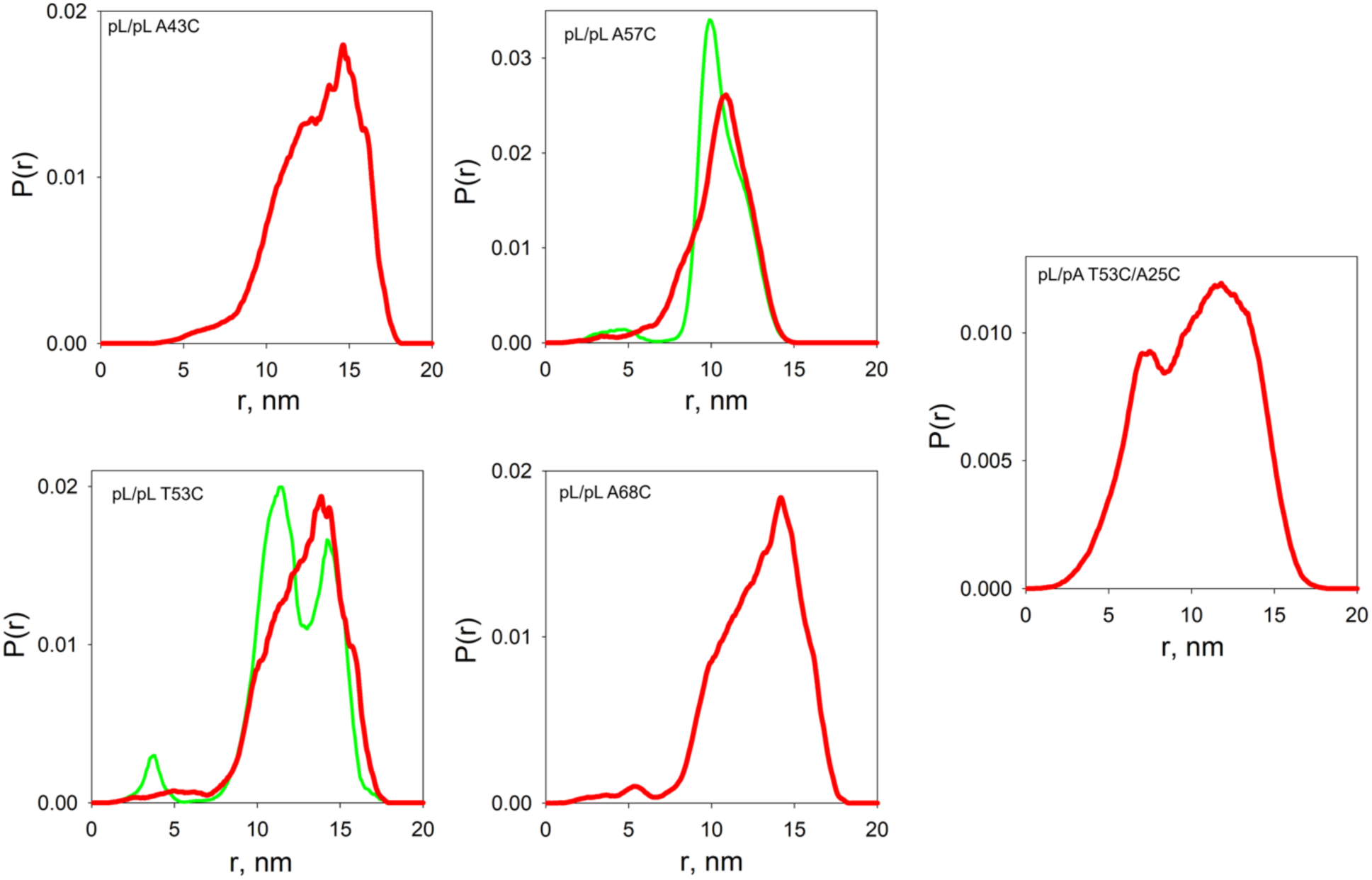
Distance probability distributions for the DEER-probed pL/pL and pL/pA electron spin systems. Red lines show distributions from the best-fit ensembles of NISTmAb, and green lines show the previously determined distributions for T53C and A57C for the Fab_2_ construct. NISTmAb distance distribution data are averaged over 400 N = 20 independent ensemble optimizations from the MC-generated structure set. NISTmAb-Fab_2_ distance distributions are averaged over 200 N = 20 independent ensemble optimizations, as reported earlier. [32]

On the other hand, distance distributions sampled by the T53C and A57C pL/pL SLAPs exhibit clear differences with respect to those in our previous study of a NISTmAb Fab_2_ fragment, indicating the impact of the Fc domain on the Fab/Fab positioning, in line with the differences in the corresponding DEER data (**Figure S1**). The two peaks observed for the T53C pL/pL spin pair in Fab_2_ are unresolved for the corresponding sites in NISTmAb, and the inter-spin distances for both the A57C and the T53C pL/pL spin pairs are lengthened in NISTmAb compared to the Fab_2_. Inter-spin pA/pL distances extracted with the NISTmAb(A25C-pA)_2_(T53C-pL)_2_ data exhibit the largest variability at (10.3 ± 3.0) nm, reflecting simultaneous contributions of both the cross and the self pL/pA pairs (**Figure 4**). The presence of a well-defined pA/pL distance distribution peak at 7.5 nm in addition to the main peak at 11.8 nm is consistent with short-range contacts between the Fab and Fc domains.

Best-fit NISTmAb ensembles contain structures with (5.13 ± 0.36) nm gyration radii (**Figure S10**). The two-domain substructures of the three-domain NISTmAb exhibit effectively indistinguishable mean and root mean square (r.m.s.) gyration radii: (4.56 ± 0.65) nm for Fab-Fab and (4.59 ± 0.62) nm for Fab-Fc. However, the former is skewed towards higher and the latter towards lower R_gyr_ values, again consistent with Fc/Fab interactions. These distributions are 70 % to 80 % broader than the R_gyr_ distribution for the entire NISTmAb, indicating broad ranges of sampled inter-domain conformations. Gyration radii of the NISTmAb Fab-Fab sub-structure are slightly elevated and more variable compared to our previous study of a NISTmAb Fab_2_ construct (4.51 nm ± 0.57 nm), losing a clear separation between the compact and the extended states previously found for Fab_2_ (**Figure S11**).

All things considered, the relative positioning of the two Fab domains in NISTmAb exhibit differences with respect to the isolated Fab_2_ (**Figure S12**). Spin/spin separations in the pL/pL pairs attached to the NISTmAb Fab-Fab substructure are both longer and more diffuse compared to those in the isolated Fab_2_ fragment. The distribution of the gyration radii of the Fab-Fab substructure in NISTmAb is also broadened with respect to the isolated Fab_2_, with the shift towards higher angles between the long axes of the Fab domains and less pronounced separation between the compact and the extended states (**Figure S11**). The population of the extended state (38 % of the Fab_2_ construct’s ensemble with R_gyr_ > 4.7 nm) increases to 48 % in the Fab-Fab substructure of NISTmAb. All these observations indicate interactions between the Fab and the Fc domains.

We separate the structures in best-fit NISTmAb ensembles into 9 classes based on whether (i) the Fab centers of mass are above or below the N-termini of the Fc domain, and (ii) the long axes of the Fab domains point up or down with respect to the Fc domain orientation (**Table S4**). With this grouping, the class with the highest population (39 %) includes one of the Fab domains centered above the Fc N-termini with its long axis pointing up, and the other Fab centered below the Fc N-termini with its long axis pointing down. The next class by population (27 %) is the commonly assumed antibody shape with both Fab domains pointing up and centered above the Fc N-termini. The third class by population (17 %) includes both Fab domains centered above the Fc N-termini, with one Fab pointing up and the other down. The populations of the remaining 6 classes do not exceed 6 %. When visualized as a distribution of the Fab centers of mass in the frame of the Fc domain, the optimized ensemble exhibits two distinct spiral bands with close contacts, covering the three most populated classes described above. Analysis of close contacts reveals that the NISTmAb Fab domains interact with the Fc via the constant regions of their light chains, and Fc interacts with Fabs via its CH2 domain (**Figure 5**).

**Figure 5.**
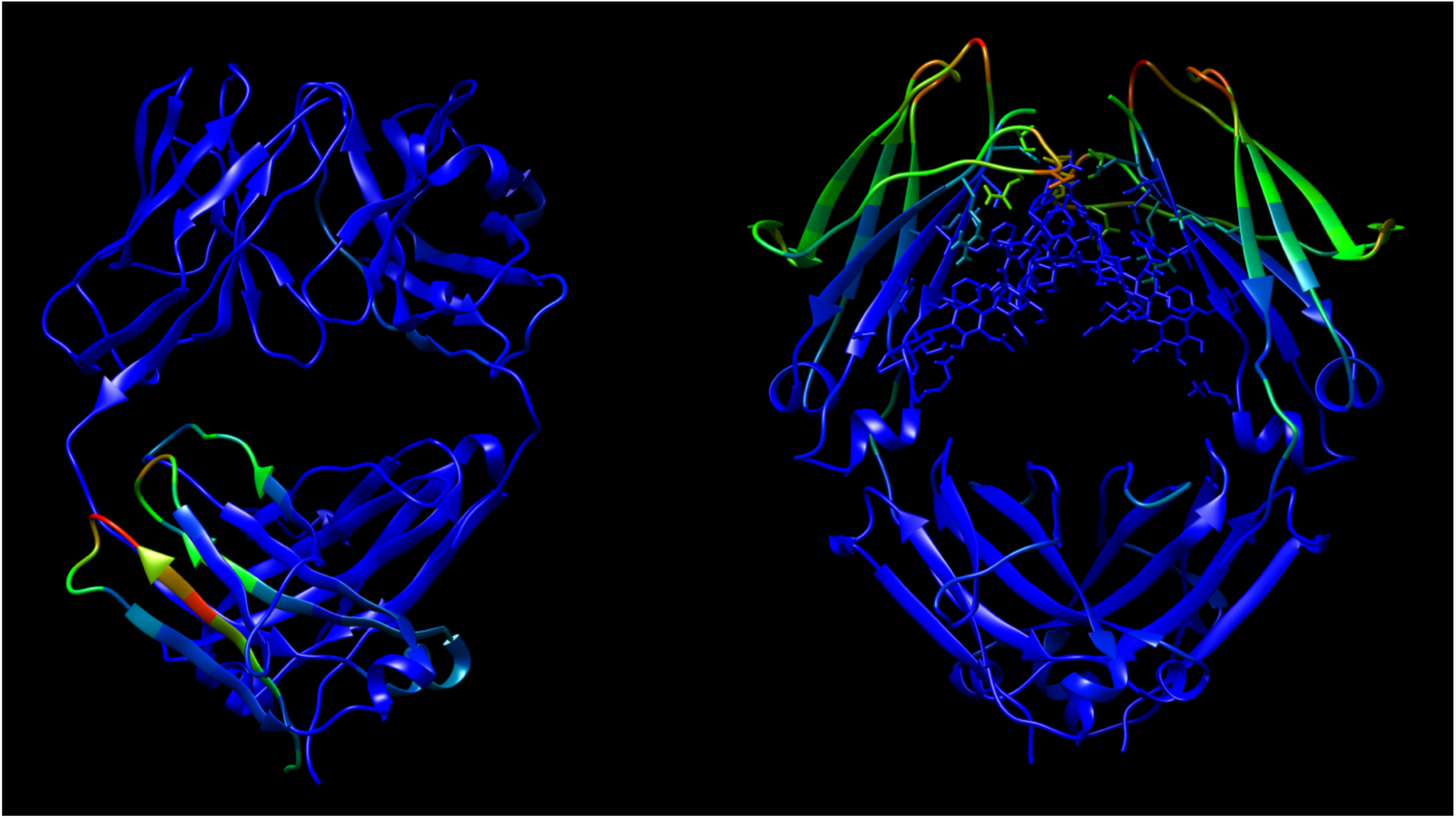
NISTmAb Fab-Fc interaction sites are mapped on the structures of the Fab domain (left) and the Fc domain (right). Sites are colored by the number of inter-domain Cα/Cα distances below 1 nm accumulated over the best-fit NISTmAb ensemble. Progression of color from blue to green to red corresponds to the increase in the numbers of Fab-Fc contacts from zero to the maximum observed.

With nine experimental SAXS and DEER datasets available in this study, we performed selective fits to assess the impact of specific components of the experimental data on the definition of the fitted ensembles. As most structural studies involving solution scattering utilize a single dataset, we began by determining the NISTmAb structural ensemble solely from the NISTmAb SAXS data. The resulting distribution of the Fab/Fc positions contains Fabs predominantly above the Fc domain (81 %, with 64 % of structures containing both Fabs above the Fc), with little density indicating Fab/Fc interactions **(Figure 6, left panels**). The addition of NISTmAb(pA)_2_ scattering data to the active restraints, possible with our electron density augmentation approach, results in a significant change in the Fab/Fc distribution, with the decrease of the Fab center of mass density above the Fc to 69 %, the decrease of the number of structures with both Fabs above the Fc to 43%, and the extension of bands of conformations reaching below the Fc N-termini (**Figure 6, center-left panels**). Inclusion of all four SAXS datasets accessible via the EDA approach further modifies the positions of the Fab centers of mass relative to the Fc (**Figure 6, center-right panels**), tightening the definition of the cluster of conformations below the Fc N-termini. Addition of the DEER data to the combined SAXS dataset (**Figure 6, right panels**) tightens the Fab center-of-mass density surrounding the Fc domain into a pair of conformational clusters. In summary, the translational positioning of the Fab and the Fc domains is clearly refined with every added dataset. However, a more nuanced picture emerges from the cross-validation statistics of the three SAXS-only fitted sets of ensembles (**Table S5**). Similar to our earlier observations for the NISTmAb Fab_2_ fragment [32], cross-validation statistics with respect to DEER data worsen as the number of fitted SAXS datasets increases from one to four, which we attribute to the lack of site-specific information in the solution scattering data. Since spin-spin distances probed by DEER are impacted by both the translational and the orientational positioning of the NISTmAb domains, the scattering data are not selective enough to define the correct rotations around the long axes of the nearly symmetrical Fab domains. Inclusion of the site-specific DEER data in the ensemble fits alleviates that deficiency (**Tables S1** and **S5**). We also hypothesize that higher precision, wider angular range, and a larger number of scattering datasets achieved for NISTmAb compared to our previous study of Fab_2_ are likely responsible for the observed suppression of this deficiency compared to the cross-validation results for Fab_2_.

**Figure 6.**
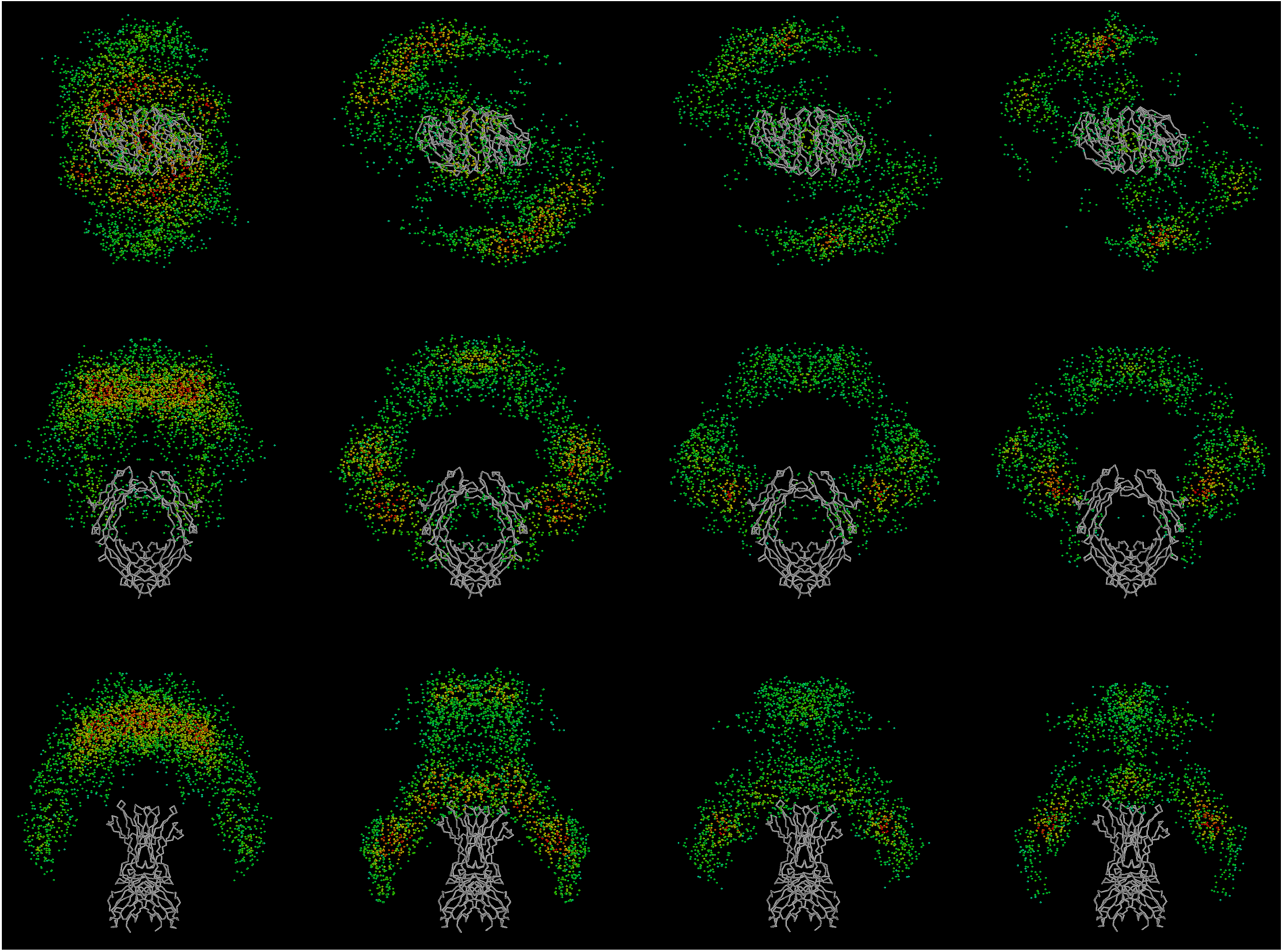
Distributions of the centers of mass of Fab domains (colored dots) with respect to the coordinate frame of the Fc domain (grey backbone) in NISTmAb. From left to right, the panels correspond to (i) the fit of SAXS data for NISTmAb, (ii) the fit of SAXS data for NISTmAb and NISTmAb(pA)_2_, (iii) the fit of all four SAXS datasets, and (iv) the fit of all SAXS and DEER datasets. Top, middle, and bottom rows show views with respect to the top, front, and side of the Fc domain in grey. The distributions are optimized from the MC-generated starting models, averaged over 100 reconstructions of 20-structure ensembles. The coordinate axes are defined by the eigenvectors of the moments of inertia tensor for the CH3 sub-domain of the orienting Fc domain. Fab center-of-mass positions are symmetrized via a π rotation around the C_2_ axis of the Fc domain (vertical for the center and right panels and perpendicular to the plane of view for the left panel). Dot colors denote the local density of structures in the best-fit ensembles, with the progression from blue to green to red corresponding to its increase.

## Discussion

In this study, we report the first experimentally determined solution conformational ensemble for a full-length monoclonal antibody. Compared to earlier work that employed fitting to a single scattering dataset and a single-structure representation for the NISTmAb [39], our integrative modeling results in a specifically restrained and experimentally validated distribution of inter-domain arrangements. The observed interactions between the NISTmAb Fab and Fc domains may provide a structural basis for solving the long-standing puzzle of the allostery between the antigen binding and the Fc receptor signaling. [40, 41] The derived ensemble also enables mapping of the accessible surfaces for both the inter-molecular interactions with external binding partners and the self-association at high protein concentrations, which is crucial in the optimization of pharmaceutical formulations. The approach used in this study is immediately applicable beyond the NISTmAb, including such important classes of biopharmaceuticals as bi-specific antibodies and antibody-drug conjugates. We also expect that the accumulation of experimentally determined conformational ensembles of flexible biomolecules such as NISTmAb will allow further progress of AI-based structure prediction, which is currently stymied by the lack of such data in the available training sets.

The structural ensemble reported here reflects both the fitted experimental data and the quality of the prior conformational distribution. Therefore, factors such as the availability of additional or more precise experimental restraints, improved data modeling from the atomic coordinates, or more accurate prior structural distributions will likely lead to further improvements in the ensemble’s definition. As it provides a direct report on model accuracy, experimental cross-validation is expected to remain a useful tool for guidance of such enhancements. Nonetheless, the broad features of the antibody’s structure determined here, including the Fab/Fc interactions, the wide range of conformations sampled by the Fab-Fc and Fab-Fab sub-structures, and impact of the Fc domain on the Fab-Fab substructure, are expected to remain relevant as they are well-conserved with respect to changes in both the data and the tested prior models.

Our results show that a single scattering dataset is insufficient for reconstruction of a conformational ensemble for a flexible multi-domain protein such as NISTmAb. However, our electron density augmentation strategy significantly enhances the model’s accuracy and represents a viable approach for increasing the information content of the scattering data with possible applications to other multi-domain proteins or RNA constructs.

Similar to our earlier observations for the two-domain Fab_2_ protein, NISTmAb ensemble refinement benefits from combining the scattering data with site-specific restraints from DEER as they help to alleviate data degeneracy that cannot be avoided with SAXS data alone, *e.g.* with respect to Fab domain rotations around their long axes. Conversely, this study provides further evidence that distance distributions beyond 10 nm can be conclusively probed with DEER on unlabeled targets by taking advantage of deuterated spin carrier proteins and direct integrated data fits, even if the individual datasets lack the ranges needed for the extraction of the inter-domain P(r) profiles.

In our view, understanding of biomolecular motions represents the greatest fundamental challenge for modern structural biology. The approach outlined in this study is a step towards overcoming this obstacle for flexibly linked multi-domain proteins.

## Materials and Methods

### Cloning, Expression, and Purification of protein A (pA) and protein L (pL) Variants

The protocols for cloning, expression, and purification of the protein A (pA) variants and protein L (pL) variants were adopted from Szalai et al. and Singh et al, respectively. [31, 32] Briefly, DNAs encoding for pA and pL variants were generated via GenScript and optimized for *Escherichia coli* (*E. coli)* expression. Each pA and pL gene encoded for a N-terminal (His)_6_ affinity tag. The DNAs were transformed into BL21 (DE3) competent *E. coli* cells (NEB); the cells containing the plasmid DNA were grown in lysogeny broth (LB) medium until an optical density at 600 nm (OD_600_) of 0.6 to 1.0 was reached, followed by cell induction using 1 mmol L^-1^ isopropyl ß-D-1-thiogalactopyranoside (IPTG). The cells were harvested by centrifugation (4 °C at 6227 x g for 20 min) and resuspended in their respective lysis buffer. The cells were lysed using an ultrasonic cell disrupter; the cellular lysate was collected after centrifugation (18413 x *g* at 4 °C for 35 min). The protein purification consisted of a nickel-sepharose affinity gravity column purification followed by size exclusion chromatography performed on an Amersham Biosciences AKTA FPLC System using a Superdex 75 10/300 GL column (Cytiva). The final samples of pA and pL were concentrated and stored at –80 °C for long-term storage.

## Deuterium and site-directed electron spin labeling of pA and pL Variants

The protocols for deuterium labeling and site-directed spin-labeling of the pA and pL variants were adapted from Szalai et al. and Singh et al. [31, 32]

## EPR spectroscopy sample preparation, measurements, and DEER data analysis

The concentration of the spin-labeled pA and pL were determined using a continuous wave (CW) electron paramagnetic resonance (EPR) spectrometer, specifically a Bruker E580 instrument operating at 9 GHz equipped with a high-sensitivity resonator at room temperature. The samples (volume = 10 μL) were placed in calibrated glass capillary tubes for the measurements. Serial dilutions of an aqueous carboxyproxyl (3-CP) solution stock were prepared; CW EPR measurements of these samples were collected and the spectra were double-integrated to generate a nitroxide concentration calibration curve. The spectra of the spin-labeled pA and pL were double integrated to determine the nitroxide concentration and the spin labeling efficiencies. The spin labeling efficiencies ranged from ≈ 40 % to ≈ 62 %.

The spin-labeled proteins were exchanged into a deuterated buffer – 20 mmol L^-1^ NaDP_i_, pD 7.5, 200 mmol L^-1^ KCl – using centrifugation devices with a molecular mass cutoff of 3 kDa for pA and pL and a molecular mass cutoff of 30 kDa for NISTmAb. The DEER samples were prepared by combining 1.0 mole equivalent of NISTmAb with 2.1 mole equivalents of spin-labeled pL and/or pA (> 95 atom % ^2^H); the combined samples were incubated at room temperature for 15 min. After incubation, the samples were concentrated to a final volume ≈ 20 μL using a centrifugation device with a molecular mass cutoff of 30 kDa. The complex samples were diluted with d^8^-glycerol to contain a final glycerol volume percent of ≈ 50 %. For the DEER measurements, the following biological and technical replicates were prepared and collected. pL-A43C* had two biological replicates with four technical replicates. pL-A57C* without pA added had three biological replicates with 12 technical replicates while samples with wt pA added had two biological replicates with seven technical replicates. pL-T53C* had three biological replicates with six technical replicates. pL-T53C* with pA-A25C* had one biological replicate with three technical replicates. pL-A68C* had one biological replicate with two technical replicates. The asterisk (*) denotes that a nitroxide spin label is present on the cysteine of the SLAP. The DEER measurements were collected on a NIST-built combined pulsed/CW EPR spectrometer [42] operating at 34 GHz. The spectrometer used a commercial resonator (Bruker QTIII), a temperature controller (Oxford), a cryostat (Oxford), and a closed-cycle liquid helium system (Bruker/ColdEdge). As previously described, 4-pulse DEER employing rectangular pulses and 8-step phase cycling were used for all the measurements.[31, 42–45] The separation between the observer and pump frequencies was 100 MHz and the pump pulse was delivered at the maximum of the nitroxide echo-detected field swept spectrum. The delay between the first and second observer pulses was between 480 ns and 500 ns. DEERLab was used for the analysis of the DEER data. [42, 46, 47]

## SAXS data collection and analysis

Samples for SAXS measurement on NISTmAb and its pL– and/or pA-containing complexes were prepared in the buffer including 20 mmol L^-1^ sodium phosphate, pH 7.5, 200 mmol L^-1^ KCl, and 5 % glycerol (volume/volume). X-ray scattering measurements were performed at beamline 12-ID-B of the Advanced Photon Source at Argonne National Laboratory. Solution X-ray scattering data were recorded on the Eiger2 9M detector (DECTRIS LLC). The wavelength (λ) of X-ray radiation was set to 0.0932 nm with the 1.9867 m sample-to-detector distance, covering q-range of up to 8.85 nm^-1^, where q = 4π sinθ/λ is the momentum transfer and 2θ is the scattering angle. Data collections were done with 40 to 45 sequential scans of 1 sec exposure at protein concentrations of 1.0 g L^-1^, 2.5 g L^-1^, and 5.0 g L^-1^, and automatically processed with the beamline’s standard software for azimuthal averaging into one-dimensional scattering profiles, automated outlier detection and removal, and buffer subtraction. Buffer-subtracted small-angle X-ray scattering intensity profiles recorded at 1.0 g L^-1^ protein concentrations were merged with the wide-angle data at 5.0 g L^-1^ to increase the data precision. Preliminary analyses including regularized Fourier transforms and Guinier fits for the lowest-angle data were carried out with the ATSAS software. [48]

## Molecular Dynamics simulations

A first set of molecular dynamics simulations (MD-1) were previously reported in Hatch et al. 2024.[49] Specifically, the simulations were run with 150 mmol L^-1^ NaCl using the NVT ensemble starting from two different initial structures, equilibrated in quadruplicate and run for 1 microsecond each (8 microseconds total sampling), resulting in 8000 equally spaced structures. Additional structures were obtained from a second set of molecular dynamics simulations (MD-2) using AmberMD and AmberTools.[50, 51] For this set, much of the same protocol was followed, again using the prepareforleap tool[52] and parameterizing with the ff14SB protein force field,[53] the glycam 06j-1 glycan force field,[54] the SPC/E (extended simple point charge) water model,[55] and the Joung-Cheatham monovalent ion force field.[56] However, in this set, the initial structure started from the PDB file developed by Bergonzo and Gallagher and all histidine residues were charged, for a net antibody charge of +12.[57] The antibody was solvated in an isotropic truncated octahedral periodic box using a minimum 3 nm solvent buffer distance to solute with closeness factor of 0.7. The system was then brought to an effective 150 mmol/L NaCl concentration by randomized swapping of ions with water molecules four times to produce four unique starting configurations, each containing 1 NISTmAb, 224404 water molecules, 603 Na+ ions, and 615 Cl- ions. Each configuration was minimized with steepest descent followed by conjugate gradient and equilibrated with decreasing positional restraints for 4 ns. They were then further equilibrated in an isobaric-isothermal (NPT) ensemble for 200 ns and finally run in a canonical (NVT) ensemble for 11.5 µs. NPT simulations used a Berendsen barostat with a relaxation time of 1.0 ps to maintain 1.0 bar pressure and a Langevin thermostat with 1.0 ps^-1^ collision frequency to maintain temperature of 298 K.[58, 59] The NVT simulations maintained a temperature of 298 K using Langevin thermostat with a collision frequency of 1.0 ps^-1^. Hydrogen mass repartitioning,[60] rigid bond constraints (SHAKE),[61] and a 4 fs timestep were used with a particle mesh Ewald cutoff of 1 nm.[62] Frames taken every 1 ns of the final 10 µs of each of the four simulations were combined and clustered into 10000 kmeans clusters based on their pair-wise RMSD values. The centroid representative structures from each cluster were combined to produce 10000 additional structures for sampling.

## Monte Carlo sampling of Fab/Fab and Fab/Fc inter-domain positions in NISTmAb

NISTmAb conformations obtained via the MD sampling were analyzed for the ranges of distances between the Cα atoms of heavy chains’ Cys223 residues in the Fab domains and Gly240 residues in the Fc domain. The obtained ranges (1.5 nm to 5.3 nm for the length of the Fab-Fc linker, and 0.7 nm to 3.8 nm for the length for the Fab-Fab linker) were set as three distance constraints. The coordinates of NISTmAb Fc domain (PDB ID: 5VGP) were positioned at the center of mass of its CH3 sub-domain (residues 346-447 in the 5VGP numbering), and rotated into the frame of the corresponding moments of inertia tensor, with the Z axis along the C_2_ axis of the CH3 sub-domain pointing from the center of mass of the CH3 domain towards the center of mass of the two CH2 domains, and the X axis along the flat face of the Fc. Two copies of the coordinates of the NISTmAb Fab domain (PDB ID: 5K8A) were randomly rotated and translated relative to the fixed Fc. The coordinates of protein A and protein L were taken from the structures of the Fc/pA and Fab/pL complexes (PDB ID 1HEZ and 5U4Y, respectively) and added to the trial positions of the Fab and Fc domains via best fits of the Cα atom stretches for residues 251-254, 309-318, and 432-436 for the Fc domain (5VGP numbering), and the Cα atoms of residues 5-23 for the Fab domain (5U4Y numbering). The coordinates of the inter-domain linkers were taken from the MD frames and best-fitted to the Cα atoms of Fabs’ residues Cys223 and Fc’s residues Gly240. Sampled NISTmAb geometries exhibiting any distances outside the MD-extracted bounds for the Cα atoms of the linker-terminating residues in the Fab and the Fc domains were rejected (Cys223 and Gly240, respectively). Geometries exhibiting any inter-domain clashes, defined as inter-domain distances between any backbone and Cβ atoms below 0.25 nm, were rejected as well. Twenty thousand geometries satisfying all imposed restraints were converted into the rotation matrices and the transaction vectors of the two Fab domains relative to the fixed Fc domain and stored for subsequent processing.

## NISTmAb ensemble optimization via joint fits of SAXS and DEER data

SAXS and DEER data for NISTmAb were predicted as described previously for Fab_2_ from the starting sets of 18000 MD-generated structures and 20000 MC-generated models. Briefly, DEER-specific spin/spin P(r) profiles were accumulated over 0.1 nm grids and SAXS data were predicted from the rotation matrices and the translation vectors of the Fab domains and the inter-domain linkers relative to the fixed Fc domain. For processing of the T53C-pL/A25C-pA DEER data, P(r) distributions were accumulated for the pL/pA, the pL/pL, and the pA/pA spin pairs.

N-member ensembles (N =2 to N = 40) were optimized via joint fits of DEER and SAXS data as described previously for a NISTmAb Fab_2_ fragment. Briefly, ensembles were randomly picked from the starting MD or MC structure sets, with SAXS data and DEER P(r) profiles averaged over all members. For the SAXS data fit, AXES formalism was used with the q-independent background and the overall scaling factor determined via a 2-dimensional optimization for every input dataset. pL/pL DEER data fits were performed by three-dimensional optimization of the modulation depth and the exponential background parameters for each input dataset. pL/pA data were fit via a routine that integrated pL/pA, pL/pL, and pA/pA distance distributions and performed five-dimensional optimizations of the pA– and the pL-specific labeling populations, the overall modulation depth and the exponential background parameters. Each refined ensemble was subjected to 100000 cycles of random swaps between the current and the prior structure sets while optimizing the combined data fit quality as the average of the χ^2^ metrics over the fitted DEER and SAXS datasets. The refined ensembles could contain multiple instances of the same structure. Cross-validations were performed by ensemble refinements while selecting specific fit and validation data subsets. Reported statistics were averaged over 100 to 400 independent ensemble optimizations. Best-fit ensembles were processed for the structural and data fit parameters including the radii of gyration, the translational and rotational inter-domain positions, and the inter-domain contacts.

## Disclaimers and Acknowledgments

This research was performed on APS beam time award (DOI: https://doi.org/10.46936/APS-188625/60013187) from the Advanced Photon Source, a U.S. Department of Energy (DOE) Office of Science user facility at Argonne National Laboratory and is based on research supported by the U.S. DOE Office of Science-Basic Energy Sciences, under Contract No. DE-AC02-06CH11357.

This research was supported in part by funding from NIST (V.A.S., C.B., A.G.) and NIH (T.S.). Partial support from NIST via award 70NANB21H105 (K.S.) is also acknowledged.

Certain commercial equipment, materials, software, or suppliers are identified in this paper to foster understanding. Such identification does not imply recommendation or endorsement by the National Institute of Standards and Technology, nor does it imply that the materials or equipment identified are necessarily the best available for the purpose.

