## Supplemental Material for "Flexible antibody structure revealed via X-ray scattering with electron density augmentation and electron paramagnetic resonance with spin carrier proteins"

| $<\chi^2>$ | SAXS,<br><br>mAb | SAXS,<br><br>$mAb(pA)_2$ | SAXS,<br><br>$mAb(pL)_2$ | SAXS,<br>$mAb(pA)_2$<br>$(pL)_2$ | DEER,<br>pL/pL,<br>A43C | DEER,<br>pL/pL<br>T53C | DEER,<br>pL/pL,<br>A57C | DEER,<br>pL/pL<br>A68C | DEER,<br>pL/pA,<br>T53C/A25C |
| --- | --- | --- | --- | --- | --- | --- | --- | --- | --- |
| MD fit | 1.29±0.11 | 1.35±0.09 | 1.18±0.06 | 1.00±0.03 | 1.05±0.01 | 0.96±0.03 | 1.24±0.11 | 1.51±0.09 | 1.09±0.04 |
| MC fit | 1.03±0.05 | 0.94±0.05 | 1.13±0.04 | 0.96±0.02 | 1.04±0.01 | 0.94±0.02 | 0.92±0.02 | 1.39±0.04 | 1.07±0.03 |
| MD cross-validation | 1.98±0.29 | 1.69±0.19 | 1.27±0.08 | 1.03±0.05 | 1.05±0.01 | 0.99±0.05 | 1.93±0.37 | 2.64±0.45 | 1.11±0.06 |
| MC cross-validation | 1.68±0.34 | 1.37±0.18 | 1.24±0.09 | 0.99±0.04 | 1.04±0.01 | 0.96±0.03 | 1.10±0.15 | 1.59±0.17 | 1.17±0.08 |

**Table S1.** $\chi^2$ values for data fit and leave-one-out cross-validation for 20-member optimized NISTmAb ensembles. The statistics are averaged over 100 independent runs from random seeds starting from the MD and the MC structure sets with the single-structure treatment of the individual Fab and Fc domains. Averages and standard deviations are reported. Each of the reported cross-validation results is calculated from the ensemble obtained by a fit of the eight remaining experimental datasets.

| Fitted Ensemble size | SAXS, mAb | SAXS, $mAb(pA)_2$ | SAXS, $mAb(pL)_2$ | SAXS, $mAb(pA)_2(pL)_2$ | DEER, pL/pL, A43C | DEER, pL/pL T53C | DEER, pL/pL, A57C | DEER, pL/pL A68C | DEER, pL/pA, T53C/A25C |
| --- | --- | --- | --- | --- | --- | --- | --- | --- | --- |
| N=2 | 4.65 ± 1.81 | 2.50 ± 0.76 | 2.74 ± 0.99 | 1.95 ± 0.84 | 1.11 ± 0.08 | 1.20 ± 0.34 | 1.89 ± 0.85 | 1.85 ± 0.63 | 1.46 ± 0.22 |
| N=3 | 3.10 ± 1.02 | 2.28 ± 0.74 | 2.26 ± 0.78 | 1.64 ± 0.59 | 1.08 ± 0.04 | 1.11 ± 0.23 | 1.84 ± 0.74 | 2.10 ± 0.85 | 1.39 ± 0.22 |
| N=4 | 2.85 ± 0.97 | 2.04 ± 0.68 | 1.67 ± 0.33 | 1.27 ± 0.20 | 1.07 ± 0.03 | 1.01 ± 0.09 | 1.85 ± 1.09 | 1.94 ± 0.66 | 1.28 ± 0.18 |
| N=5 | 2.76 ± 0.99 | 1.67 ± 0.47 | 1.54 ± 0.25 | 1.26 ± 0.25 | 1.06 ± 0.01 | 1.06 ± 0.15 | 1.57 ± 0.65 | 1.78 ± 0.52 | 1.29 ± 0.15 |
| N=10 | 2.06 ± 0.66 | 1.56 ± 0.28 | 1.33 ± 0.15 | 1.07 ± 0.10 | 1.05 ± 0.02 | 1.01 ± 0.06 | 1.4<br>2± 0.53 | 1.66 ± 0.32 | 1.25 ± 0.17 |
| N=20 | 1.68 ± 0.34 | 1.37 ± 0.18 | 1.24 ± 0.09 | 0.99 ± 0.04 | 1.04 ± 0.01 | 0.96 ± 0.03 | 1.10 ± 0.15 | 1.59 ± 0.17 | 1.17 ± 0.08 |
| N=40 | 1.51 ± 0.19 | 1.34 ± 0.11 | 1.20 ± 0.05 | 0.98 ± 0.03 | 1.04 ± 0.01 | 0.95 ± 0.02 | 1.05 ± 0.13 | 1.48 ± 0.08 | 1.14 ± 0.06 |

**Table S2.** $\chi^2$ values for leave-one-out cross-validation with the fitted ensemble sizes from N = 2 to N = 40. Best-fit ensembles are accumulated over 100 independent optimization runs from random seeds starting from the MC ensemble with a single-structure treatment of the individual Fab and Fc domains. Averages and standard deviations are reported.

| $\chi^2$ | SAXS, mAb | SAXS, $mAb(pA)_2$ | SAXS, $mAb(pL)_2$ | SAXS, $mAb(pA)_2(pL)_2$ | DEER, pL/pL, A43C | DEER, pL/pL T53C | DEER, pL/pL, A57C | DEER, pL/pL A68C | DEER, pL/pA, T53C/A25C |
|---|---|---|---|---|---|---|---|---|---|
| N=2 | 2.96 ± 0.80 | 1.79 ± 0.54 | 1.77 ± 0.58 | 1.57 ± 0.48 | 1.09 ± 0.04 | 1.12 ± 0.32 | 1.50 ± 0.37 | 1.65 ± 0.28 | 1.42 ± 0.24 |
| N=3 | 1.72 ± 0.29 | 1.49 ± 0.29 | 1.61 ± 0.41 | 1.33 ± 0.21 | 1.08 ± 0.03 | 1.05 ± 0.15 | 1.32 ± 0.37 | 1.61 ± 0.21 | 1.34 ± 0.17 |
| N=4 | 1.60 ± 0.28 | 1.28 ± 0.25 | 1.33 ± 0.20 | 1.18 ± 0.17 | 1.07 ± 0.03 | 1.01 ± 0.15 | 1.20 ± 0.26 | 1.50 ± 0.22 | 1.26 ± 0.16 |
| N=5 | 1.42 ± 0.21 | 1.22 ± 0.17 | 1.32 ± 0.13 | 1.12 ± 0.11 | 1.06 ± 0.03 | 0.98 ± 0.06 | 1.11 ± 0.14 | 1.48 ± 0.18 | 1.21 ± 0.13 |
| N=10 | 1.17 ± 0.12 | 1.03 ± 0.11 | 1.18 ± 0.08 | 1.01 ± 0.05 | 1.05 ± 0.01 | 0.95 ± 0.03 | 1.01 ± 0.08 | 1.40 ± 0.06 | 1.13 ± 0.07 |
| N=20 | 1.03 ± 0.05 | 0.94 ± 0.05 | 1.13 ± 0.04 | 0.96 ± 0.02 | 1.04 ± 0.01 | 0.94 ± 0.02 | 0.92 ± 0.02 | 1.39 ± 0.04 | 1.07 ± 0.03 |
| N=40 | 0.99 ± 0.03 | 0.91 ± 0.03 | 1.10 ± 0.03 | 0.94 ± 0.02 | 1.04 ± 0.01 | 0.93 ± 0.01 | 0.91 ± 0.02 | 1.37 ± 0.02 | 1.05 ± 0.02 |

**Table S3.** Data fit $\chi^2$ values with the ensemble sizes from N = 2 to N = 40. Best-fit ensembles are accumulated over 100 independent optimization runs from random seeds starting from the MC ensemble with a single-structure treatment of the individual Fab and Fc domains. Averages and standard deviations are reported.

| Structure populations | $\theta_{Fc\text{-}Fab,1} > 0$, $\theta_{Fc\text{-}Fab,2} > 0$ | $\theta_{Fc\text{-}Fab,1} > 0$, $\theta_{Fc\text{-}Fab,2} < 0$ | $\theta_{Fc\text{-}Fab,1} < 0$, $\theta_{Fc\text{-}Fab,2} < 0$ |
|---|---|---|---|
| $\alpha_{Fc\text{-}Fab,1} > 0$, $\alpha_{Fc\text{-}Fab,2} > 0$ | **26.6 %** | **16.9 %** | 2.5 % |
| $\alpha_{Fc\text{-}Fab,1} > 0$, $\alpha_{Fc\text{-}Fab,2} < 0$ | 5.8 % | **39.2 %** | 4.4 % |
| $\alpha_{Fc\text{-}Fab,1} < 0$, $\alpha_{Fc\text{-}Fab,2} < 0$ | 0.3 % | 1.7 % | 2.6 % |

**Table S4.** Populations of best-fit NISTmAb structures separated by the signs of the $\theta$ (the elevation of Fab center of mass in the frame of the Fc domain), and the $\alpha$ (the orientation of the long axis of the Fab domains relative to the Fc domain) angles. The most populated classes described in the main text are shown in bold. Best-fit ensembles are averaged over 400 independent optimization runs starting from the MC ensembles with a single-structure treatment of the individual Fab and Fc domains. Sampling uncertainty is 1.6 %.

| | SAXS,<br>mAb | SAXS,<br>$mAb(pA)_2$ | SAXS,<br>$mAb(pL)_2$ | SAXS,<br>$mAb(pA)_2(pL)_2$ | DEER,<br>pL/pL,<br>A43C | DEER,<br>pL/pL<br>T53C | DEER,<br>pL/pL,<br>A57C | DEER,<br>pL/pL<br>A68C | DEER,<br>pL/pA,<br>T53C/A25C | DEER<br>Average |
|---|---|---|---|---|---|---|---|---|---|---|
| Fitted data: | | | | | | | | | | |
| None<br>(initial ensemble) | 11.95 | 9.73 | 6.74 | 7.31 | 1.04 | 1.38 | 1.41 | 1.88 | 1.28 | 1.40 |
| SAXS, mAb | **0.90 ± 0.03** | 2.20 ± 0.48 | 1.21 ± 0.19 | 1.95 ± 0.53 | 1.06 ± 0.02 | 1.50 ± 0.43 | 1.47 ± 0.48 | 2.05 ± 0.49 | 1.34 ± 0.15 | 1.48 |
| SAXS, mAb<br>SAXS, $mAb(pA)_2$ | **0.97 ± 0.04** | **0.85 ± 0.03** | 1.22 ± 0.21 | 1.22 ± 0.18 | 1.06 ± 0.02 | 1.49 ± 0.39 | 1.48 ± 0.47 | 2.01 ± 0.47 | 1.22 ± 0.10 | 1.45 |
| SAXS, mAb<br>SAXS, $mAb(pA)_2$<br>SAXS, $mAb(pL)_2$<br>SAXS, $mAb(pA)_2(pL)_2$ | **0.99 ± 0.05** | **0.90 ± 0.05** | **0.91 ± 0.04** | **0.94 ± 0.02** | 1.07 ± 0.03 | 1.60 ± 0.44 | 1.64 ± 0.44 | 2.14 ± 0.47 | 1.19 ± 0.10 | 1.53 |

**Table S5.** Fit and cross-validation $\chi^2$ values NISTmAb ensemble optimizations against SAXS data. Best-fit ensembles are accumulated over 100 optimization runs with N = 20 from random seeds starting from the MC-generated structures with single-structure treatment of the individual Fab and Fc domains. Averages and standard deviations are reported. The entries corresponding to the data included in the fits are highlighted in blue.

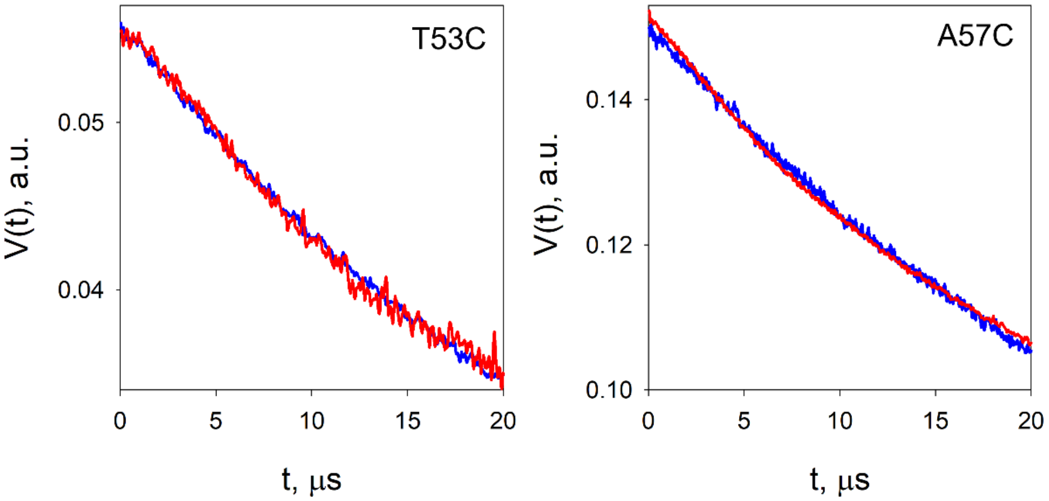


**Figure S1.** Comparison of the pL/pL DEER data recorded for NISTmAb-$Fab_2(T53C\text{-}pL)_2$ and NISTmAb$(T53C\text{-}pL)_2$ samples (red and blue, respectively). The data were superimposed via optimization of the $a$ and $k$ parameters in the multiplicative background adjustment term $w(t) = a*\exp(-kt)$. Both comparisons show systematic differences, with the effect more apparent for A57C due to the data’s higher precision.

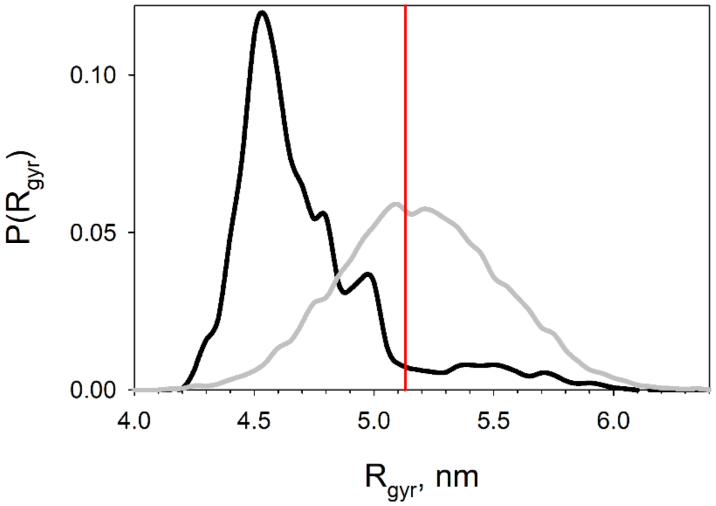


**Figure S2.** The distributions of NISTmAb structures’ gyration radii in the initial MD ensemble (black, 18000 structures) and the MC ensemble (grey, 20000 structures). The red vertical line corresponds to the $R_{gyr}$ = 5.13 nm value obtained via Guinier fit of the lowest-angle SAXS data for NISTmAb.

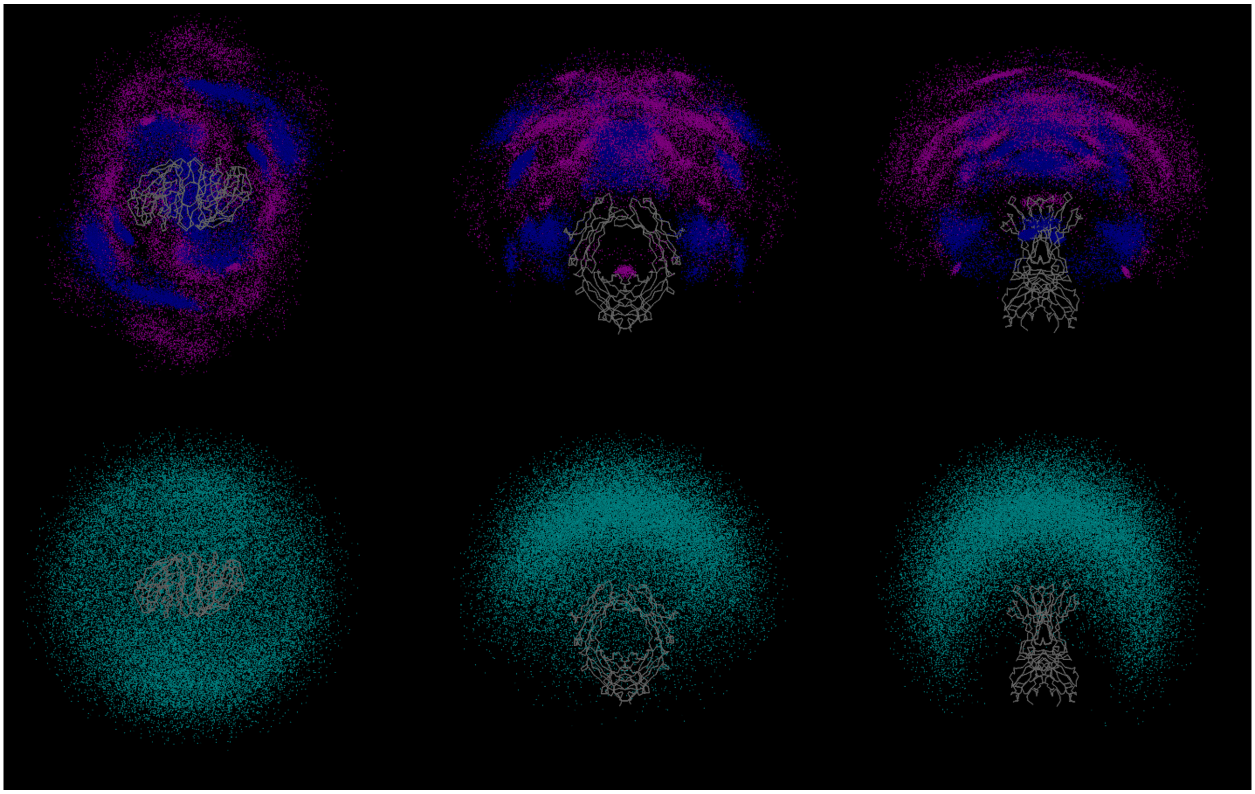

**Figure S3.** Distributions of the centers of mass of the NISTmAb Fab domains in the frame of the Fc domain for the initial MD ensemble (top row, 18000 structures) and the MC ensemble (bottom row, 20000 structures). The Fc domain is shown as backbone from the top (left), the front (middle), and the side (right). The three orientations of the Fc domain are obtained as the eigenvectors of the moments of inertia tensor of its dimeric CH3 domain. Each Fab center of mass is shown as a colored dot. For the MD-based distribution (top row), magenta and blue colors correspond to the MD-1 and MD-2 sets, respectively (see **Methods**).

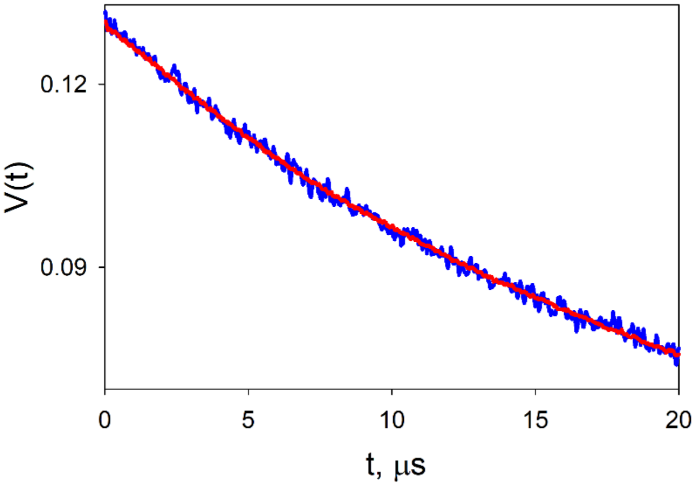


**Figure S4.** Comparison of the pL/pL DEER data recorded for $\text{NISTmAb(A57C-pL)}_2$ and $\text{NISTmAb(A57C-pL)}_2\text{(wt-pA)}_2$ samples (red and blue, respectively). The data were superimposed via optimization of the $a$ and $k$ parameters in the multiplicative background correction term $w(t) = a*\exp(-kt)$. The two datasets show no systematic discrepancies within the measurement uncertainties.

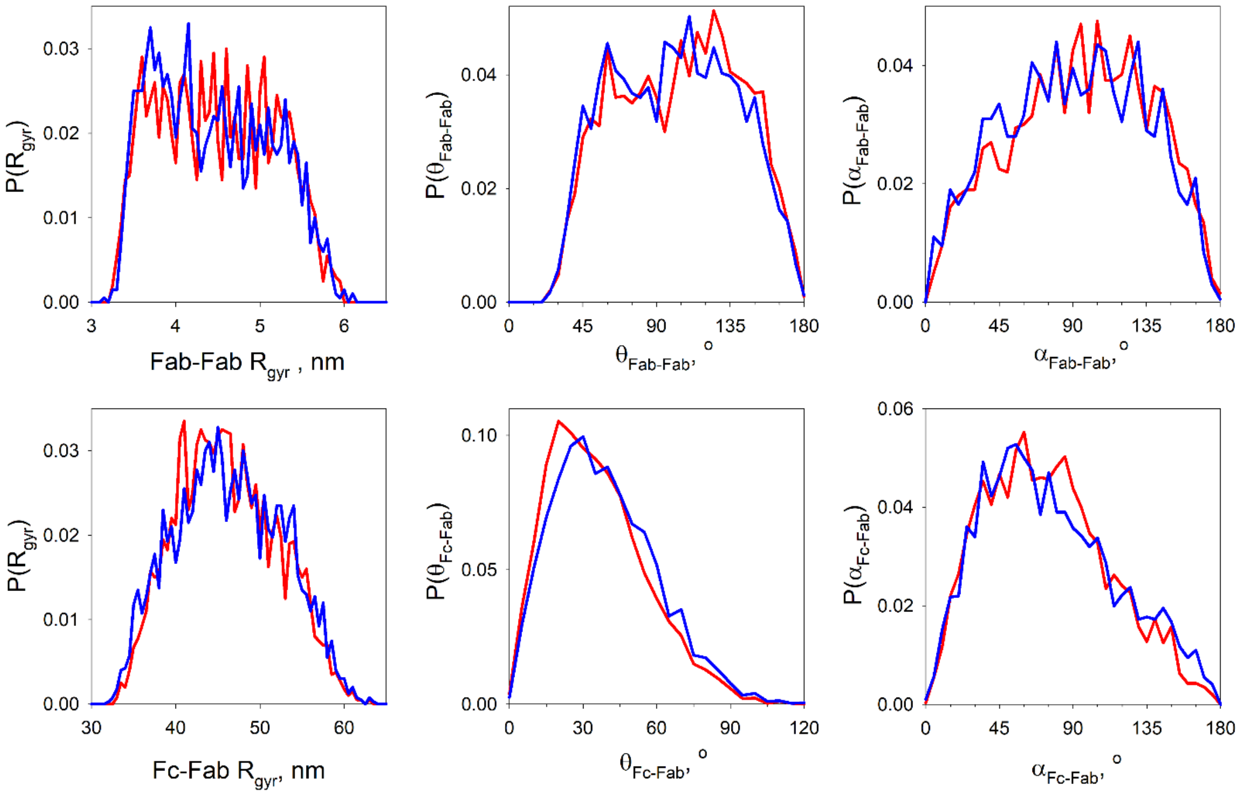


**Figure S5.** Distributions of Fab-Fab (top row) and Fc-Fab (bottom row) inter-domain structural parameters determined by NISTmAb ensemble fits to the SAXS and DEER recorded in the absence of protein A (red) and in the presence of protein A (blue). Each distribution is averaged over 100 20-member NISTmAb structural ensembles fits from random initial seeds starting from the MC structure set. Radii of gyration are calculated over Fab-Fab (top, left) and Fc-Fab (bottom, right) sub-structures of the NISTmAb. $\theta$ angles denote the longitudinal (North-South) positioning of the center of mass of one Fab domain relative to another Fab (top, center) or the Fc domain (bottom, center). $\alpha$ angles are those between the long axes of the two Fab domains (top, right) or the Fc and the Fab domains (bottom, right). Coordinate axes are defined as the eigenvalues of the moments of inertia tensors for the Fab domains or the CH3 sub-domain of the Fc domain.

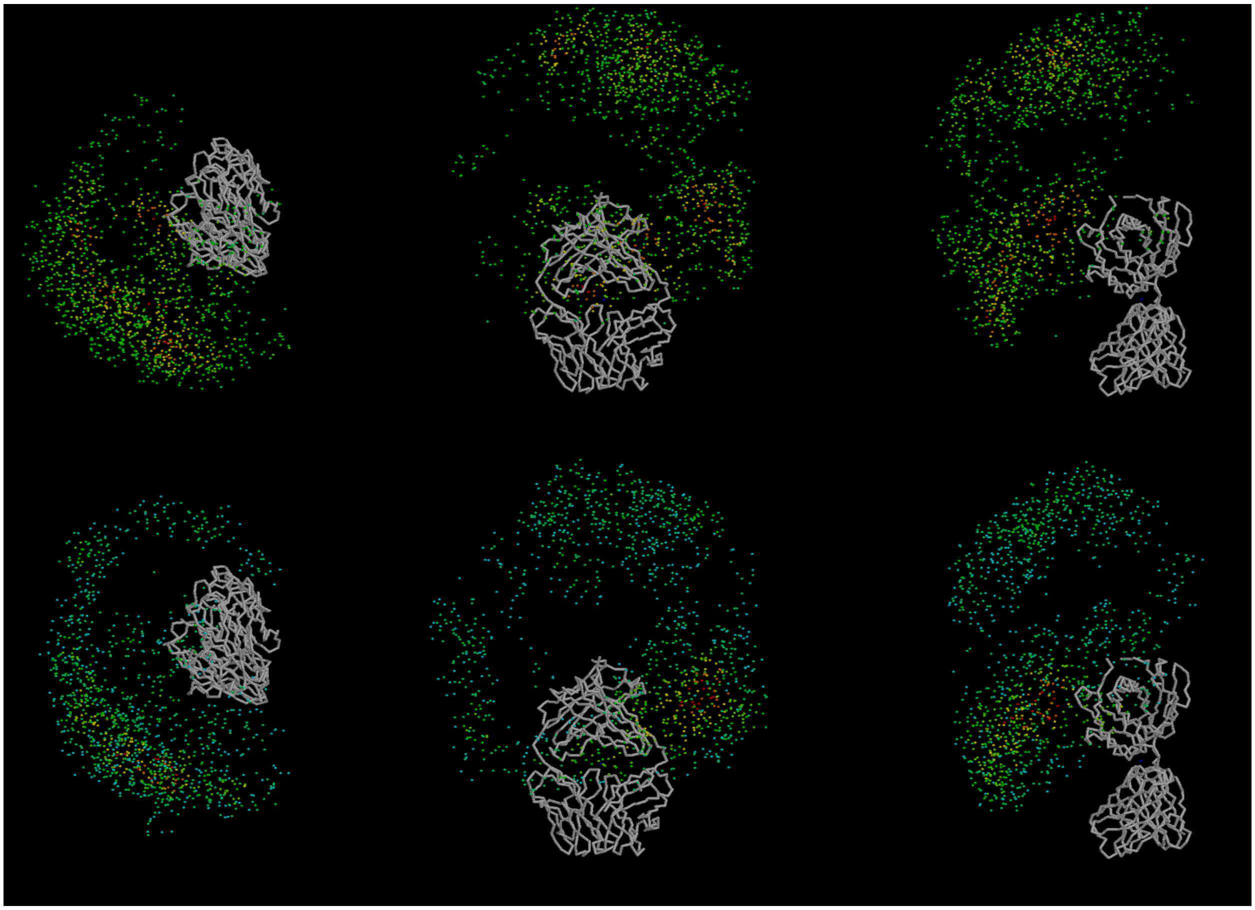

**Figure S6.** The distributions of the centers of mass of one Fab domain (colored dots) with respect to the coordinate frame of another Fab (grey backbone) in NISTmAb. The top row shows the distribution from the ensembles fitted to the SAXS and DEER data recorded on samples without protein A (NISTmAb and $NISTmAb(pL)_2$ SAXS, as well as all pL/pL DEER including $NISTmAb(A57C\text{-}pL)_2$. The bottom row shows the distribution from the ensembles determined against SAXS and DEER data recorded on the samples including Fc-bound protein A ($NISTmAb(pA)_2$ and $NISTmAb(pA)_2(pL)_2$ SAXS, as well as $NISTmAb(A57C\text{-}pL)_2(wt\text{-}pA)_2$ and $NISTmAb(A57C\text{-}pL)_2(A25C\text{-}pA)_2$ DEER). Each distribution is averaged over 100 20-member NISTmAb structural ensembles optimized from random initial seeds starting from the MC structure set. Left, center, and right panels show views with respect to the top, front, and side of the orienting Fab domain in grey. The coordinate axes are defined by the eigenvalues of the moments of inertia tensor for the orienting Fab domain (grey backbone). Dot colors denote the local density of structures in the best-fit ensembles with the progression from blue to green to red corresponding to its increase; the most populated center of mass positions are therefore colored in red.

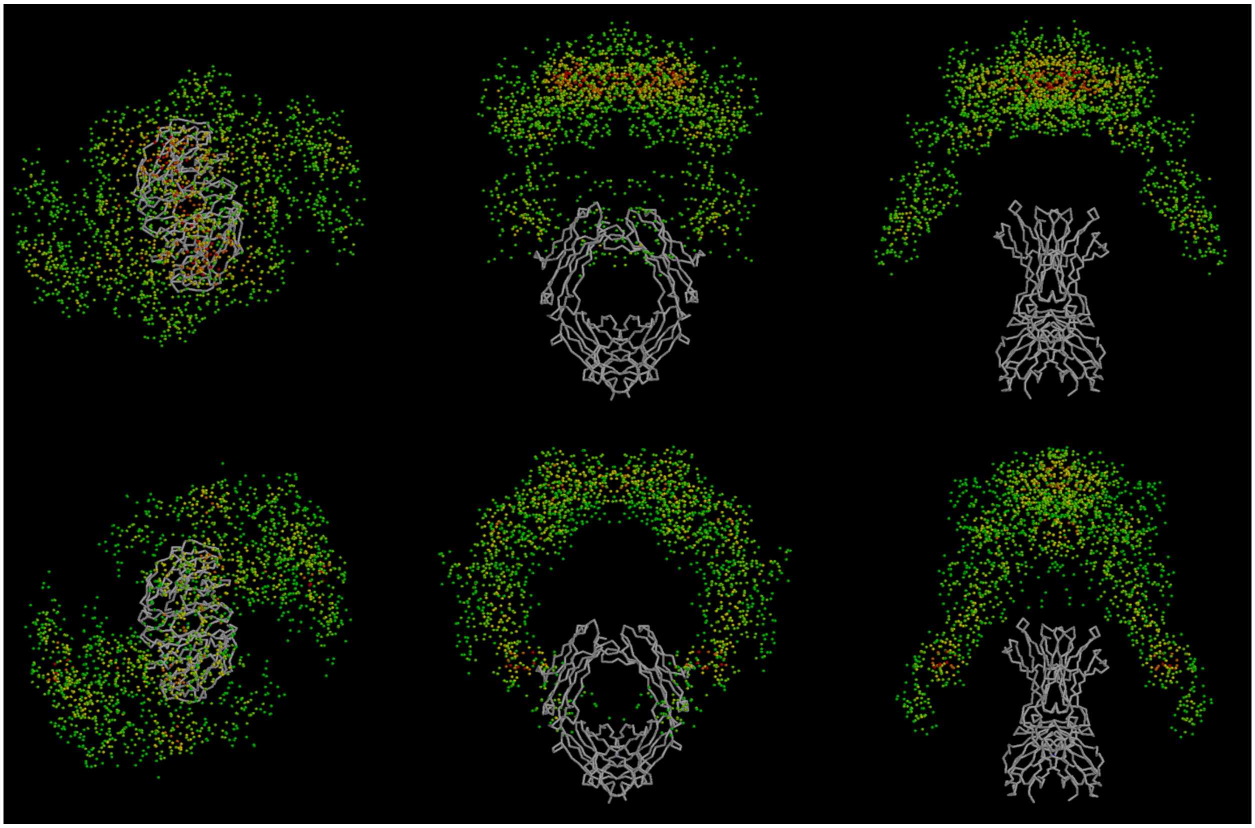

**Figure S7.** Distributions of the centers of mass of Fab domains (colored dots) with respect to the coordinate frame of the Fc domain (grey backbone) in NISTmAb. The top row shows the distribution from the ensembles fitted to the SAXS and DEER data recorded on samples without protein A (NISTmAb and NISTmAb(pL)$_2$ SAXS, as well as all pL/pL DEER, including NISTmAb(A57C-pL)$_2$. The bottom row shows the distribution from the ensembles determined against SAXS and DEER data recorded on the samples including Fc-bound protein A (NISTmAb(pA)$_2$ and NISTmAb(pA)$_2$(pL)$_2$ SAXS, as well as NISTmAb(A57C-pL)$_2$(wt-pA)$_2$ and NISTmAb(A57C-pL)$_2$(A25C-pA)$_2$ DEER). Each distribution is averaged over 100 20-member NISTmAb structural ensembles optimized from random initial seeds starting from the MC structure set. Left, center, and right panels show views with respect to the top, front, and side of the orienting Fc domain in grey. The coordinate axes are defined by the eigenvalues of the moments of inertia tensor for the CH3 sub-domain of the orienting Fc domain. Fab center of mass positions are symmetrized via a $\pi$ rotation around the $C_2$ axis of the Fc domain (vertical for the center and right panels and perpendicular to the plane of view for the left panel). Dot colors denote the local density of structures in the best-fit ensembles with the progression from blue to green to red corresponding to its increase; red color thus corresponds to the most populated structures

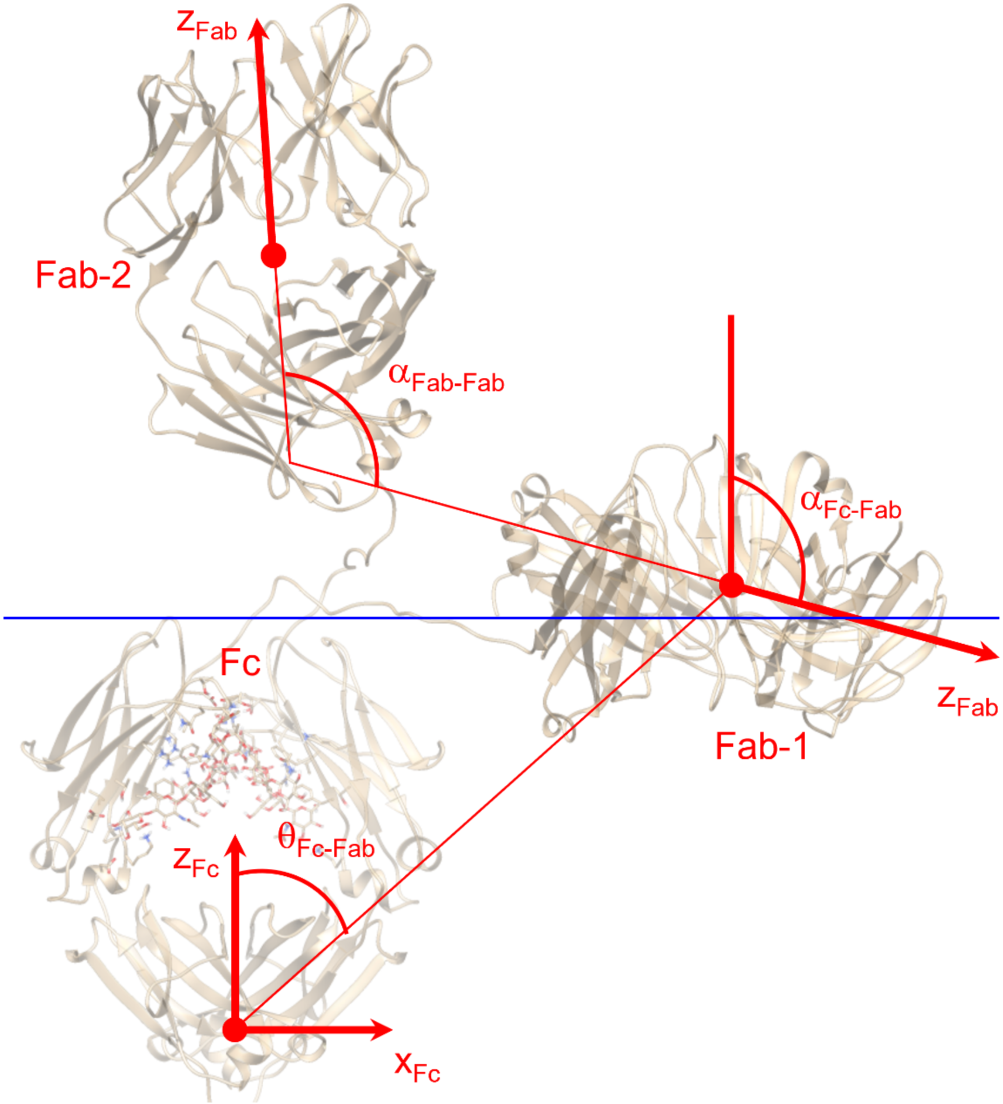


**Figure S8.** Schematic representation of the inter-domain variables in NISTmAb. Domain centers of mass are shown by red circles, and the orientational axes as arrows. In the case of Fc, only its CH3 sub-domain is used to define its center and orientation. Th coordinate axes for each domain are defined as the eigenvalues of the respective moments of inertia tensors. For the definition of Fabs relative to the Fc, NISTmAb is translated and rotated into the coordinate frame of the Fc domain, as shown. The $\alpha_{Fc-Fab}$ angles are between the ***z*** axes of the Fab domains and the ***z*** axis of the Fc domain. The $\theta_{Fc-Fab}$ angles are the elevation (latitude angles) of the vectors connecting the centers of mass of the Fc and the Fab domain and the ***z*** axis of the Fc domain. The $\alpha_{Fab-Fab}$ angle is between the ***z*** axes of the two Fab domains. The blue line illustrates the separation between the center of mass of the Fab domains that are above or below the Fc domain.

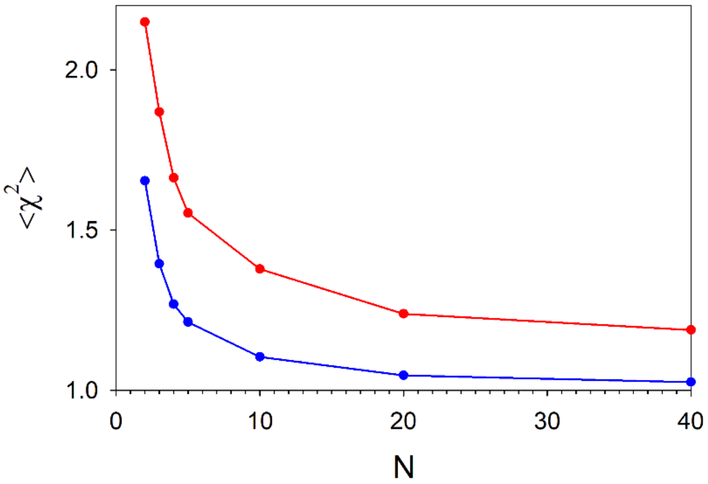


**Figure S9.** Data fit and leave-one-out cross-validation $\chi^2$ values (blue and red, respectively) averaged over the 9 individual SAXS and DEER datasets for NISTmAb ensemble optimizations while varying the maximum fitted ensemble size from N = 2 to N = 40. The reported statistics are averaged over 100 20-member NISTmAb structural ensembles obtained from random initial seeds starting from the MC structure set. Dataset-specific $\chi^2$ values are reported in **Tables S3 and S4**.

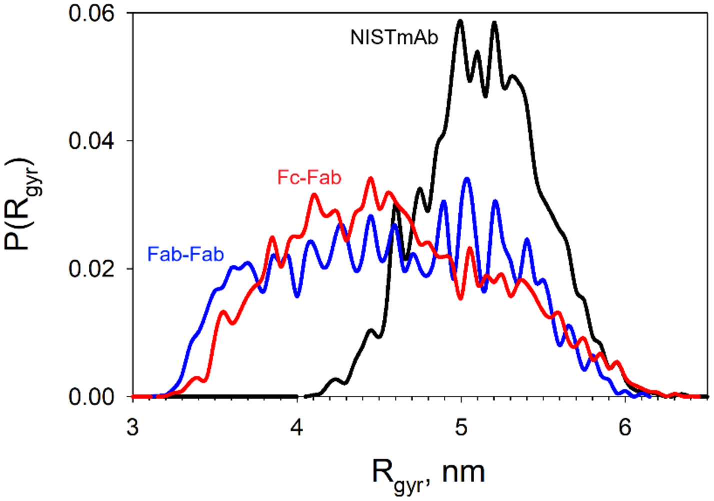


**Figure S10.** Distributions of the gyration radii in the best-fit NISTmAb ensembles. The data for the complete NISTmAb structures are shown in black. The distributions for the NISTmAb Fc-Fab and Fab-Fab sub-structures are shown in red and blue, respectively. The reported statistics are averaged over 400 20-member NISTmAb structural ensembles obtained from random initial seeds starting from the MC structure set.

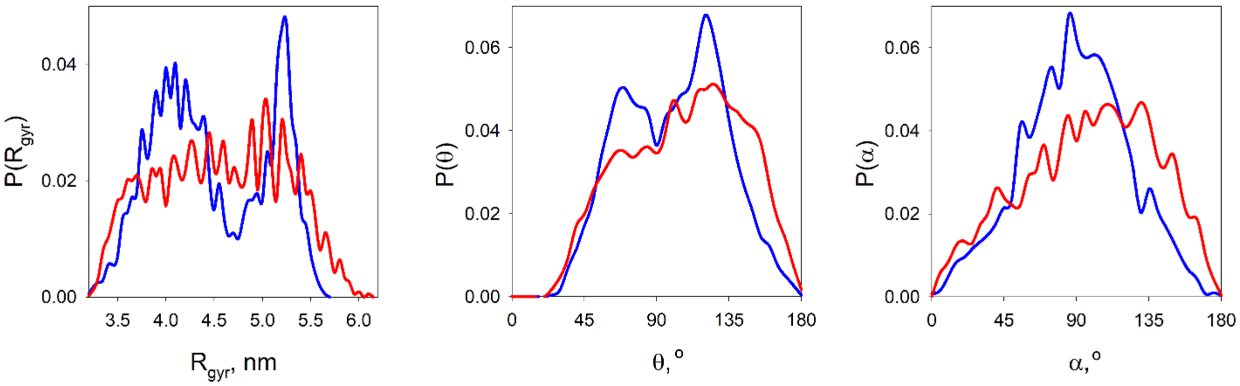


**Figure S11.** Distributions of the structural parameters for the cleaved $Fab_2$ construct of NISTmAb (blue) and the Fab-Fab sub-structure of the intact NISTmAb (red), both extracted from the ensembles fitted to the respective SAXS and DEER data. The left panel shows the radii of gyration. The center panel shows the $\theta$ angles denoting the longitudinal (North-South) positioning of the center of mass of one Fab domain relative to the frame of the other Fab. The right panel shows the $\alpha$ angles between the long (z) axes of the two Fab domains. Coordinate frames are defined as the eigenvalues of the Fab domains’ moments of inertia tensors. The distributions are averaged over 200 (NISTmAb-$Fab_2$) and 400 (NISTmAb) 20-member structural ensembles.

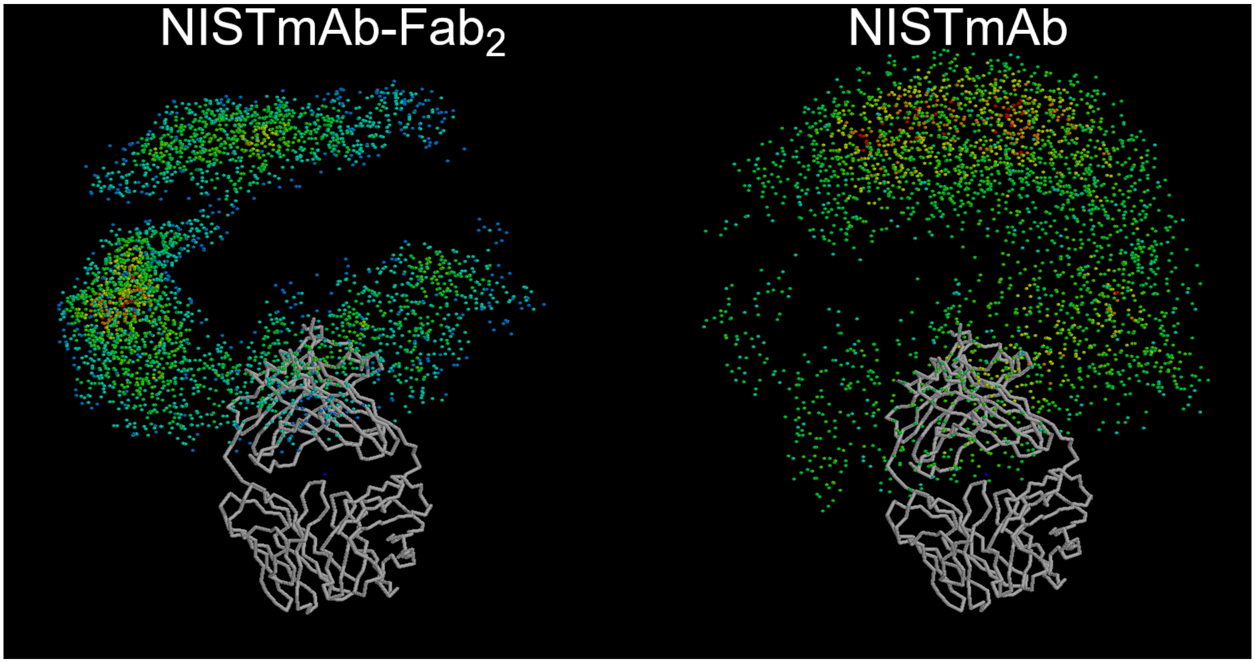


**Figure S12.** Distributions of the centers of mass of one Fab domain (colored dots) with respect to the coordinate frame of another Fab (grey backbone) in NISTmAb-$Fab_2$ (left) and NISTmAb (right). The data are accumulated over 200 20-member structural ensembles. The coordinate frames are defined by the eigenvalues of the moments of inertia tensor for the orienting Fab domain (grey backbone). Dot colors denote the local density of structures in the best-fit ensembles with the progression from blue to green to red corresponding to its increase; the most populated structures are therefore colored red.
